# Pathway reconstitution in *Salvia officinalis* and *Nicotiana benthamiana* shows host-dependent partitioning of abietane diterpenes

**DOI:** 10.64898/2026.12.26.776874

**Authors:** Gayathri Thashanamoorthi, Bharadwaj Revuru, D Rashmi, Sathishkumar Ramalingam

**Affiliations:** Plant Genetic Engineering Laboratory, Department of Biotechnology, Bharathiar University, Coimbatore, India 641046; Department of Biochemistry, JSS Medical College, JSS Academy of Higher Education and Research, Mysore, Karnataka, India

**Keywords:** Carnosol, Carnosic acid, Metabolic engineering, *Salvia officinalis*, Homologous overexpression, Transient Expression System, Native pathway engineering

## Abstract

*Salvia officinalis* (sage) is an aromatic herb of Mediterranean origin, cultivated worldwide for culinary and medicinal use. Sage leaves accumulate abietane diterpenes, mainly carnosic acid (CA) and its oxidation product, carnosol (CO), which are strong antioxidants and have been reported to have anticancer and neuroprotective activities. CA and CO are permitted as natural food preservatives, and commercial demand for them in the pharmaceutical and food sectors is steadily increasing. *In planta* yields are very low, and metabolic channelling, pathway regulation, and feedback control of CO formation in native tissues remain poorly understood, making large-scale production impossible. In the present study, we employed *in situ* sage system to study the appropriate *in planta* metabolic pathway. From the leaf transcriptome, we identified the candidates *Kaurene Synthase-like* (*SoKSL*), *Hydroxyferruginol Synthase* (*SoHFS*) and *Carnosic acid Synthase* (*SoCYP76AK6*). Transient overexpression of *SoKSL, SoHFS,* and *SoCYP76AK6*, individually and in different combinations, altered the diterpene profile of sage leaves and revealed branch points that divert flux toward other abietanes, while knockdown of the same genes reduced CA and CO, confirming their metabolic function. To the best of our knowledge, the expression characteristics of these genes were previously characterised only in heterologous hosts such as yeast; in addition, this is the first report on expression features of the genes in the native background, which allowed us to follow pathway dynamics and the modulation of the complex *Salvia* diterpene network. We have also reconstituted the complete cascade simultaneously in *S. officinalis* and *Nicotiana benthamiana*. CO accumulation was significantly lower in *N. benthamiana* than in sage, indicating that the native chassis provides a better metabolic background for scalable diterpene production.

**Highlights:**

- *In planta* native pathway engineering in *Salvia officinalis* for the production of carnosol and carnosic acid.
- Homologous expression of carnosol biosynthetic genes modulates the diterpene biosynthesis in garden sage.
- First comparative co-expression studies in the homologous (*S. officinalis*) and heterologous (*N. benthamiana*) platforms of CA and CO production.
- Carnosol accumulation was significantly higher in native system than the heterologous platforms

## 1. Introduction

Terpenes are known to be biosynthesized from the five-carbon precursors, such as, isopentenyl pyrophosphate (IPP) and dimethylallyl pyrophosphate (DMAPP), produced by the methylerythritol phosphate (MEP) and mevalonate (MVA) pathways, respectively. Prenyltransferases join these units head-to-tail to form linear prenyl diphosphate intermediates that are further modified into more than 80,000 structurally diverse terpenoids (Christianson, 2017). In higher plants, terpenes are found to participate in both primary and secondary metabolism, including the biosynthesis of hormones, such as, gibberellins, cytokinins, brassinosteroids, and strigolactones, while other terpenoids have been shown to contribute to the acquisition of lineage-specific environmental adaptations. Possession of wide range of bioactivities of the terpenoids makes them important ingredients in the pharmaceutical, agricultural, food, and cosmetic industries (Pichersky and Raguso, 2018; Zhou and Pichersky, 2020). Distinctly, diterpenes are shown to be of pharmaceutical and economic interest. Examples of commercially important diterpenoids include paclitaxel, ingenol mebutate, forskolin, triptolide, salvinorin A, CA, and CO (Mafu and Zerbe, 2018).

Diterpene biosynthesis have been characterised to begin with 20-carbon geranylgeranyl pyrophosphate (GGPP), which is synthesized by GGPP synthase by condensing a DMAPP with three IPP units (Wang et al. 2022). A class II diterpene synthase, Copalyl Pyrophosphate Synthase (CPS), protonates GGPP to produce the labdane-type intermediate copalyl pyrophosphate (CPP). Class I enzymes such as kaurene Synthase-Like (KSL) then cyclize CPP, losing the diphosphate group (Jia et al. 2022). The resulting backbone is further modified by regioselective oxidation, reduction, dehydrogenation, isomerization, and dimerization, largely catalyzed by cytochrome P450 monooxygenases (CYPs) (Bathe and Tissier, 2019).

CA and CO are the two major abietane-type diterpenes in *Salvia* species, including *S. officinalis*, *S. fruticosa*, and *S. rosmarinus*. Both the species are known to exhibit potent antioxidant, antispasmodic, antiallergic, and anticancer activities (Farhadi et al. 2023; Loussouarn et al. 2017). CA was first identified in *S. officinalis* and has since been reported in seven of the 70 genera of the Mentheae, including *Salvia*, *Lepechinia*, *Origanum*, and *Thymus* (Birtić et al. 2015); both compounds have been approved as food additives in the European Union, China, and Japan. CA’s pharmacokinetics and effects on multiple cancer-related signalling pathways were well analyzed, supporting its potential application as an anticancer agent (Chen et al. 2024). Mechanistically, CA acts as a potent chemical quencher of reactive oxygen species (ROS), whereas CO mainly interrupts lipid-peroxidation chain reactions. *In planta*, CA protects chloroplasts from oxidative stress via spatially regulated compartmentation and promotes accumulation of its oxidised derivatives (Munné-Bosch et al. 2001; Loussouarn et al. 2017). In the biosynthetic pathway of CA and CO in *Salvia* species, GGPP is cyclized by CPS to CPP and then by KSL to miltiradiene/abietatriene. Subsequent CYP-mediated oxidations produce ferruginol and 11-hydroxyferruginol, which are converted to CA and subsequently oxidized to CO. CA are known to be accumulating mainly in the glandular trichomes of young leaves. Further, ferruginol acts as a common precursor, yielding various diterpenes such as sugiol, salviol, pisiferic acid, and related compounds. (Božić et al. 2015; Ignea et al. 2016; Scheler et al. 2016).

*S. officinalis* is a perennial Lamiaceae shrub whose leaves are rich in terpenes and flavonoids (Ghorbani and Esmaeilizadeh 2017) and is commonly found in the Mediterranean, Middle East, North America, Southeast Asia, and India (Akacha et al. 2024). It accumulates CA and CO together with other diterpenes such as salviol, sugiol, and pisiferic acid. Low *in planta* levels remain the bottleneck for large-scale extraction. Although pathways for several specialised metabolites, including CO, have been reconstituted in heterologous systems such as yeast (Li et al. 2022), homologous systems are preferable to study pathway dynamics, precursor availability, and regulatory control. We have previously established a transient expression system in *S. officinalis* leaves and showed that the ethylene-responsive transcription factor, *Sm*ERF6, increases CA and CO accumulation (Revuru et al. 2025).

Here, we extend this homologous transient expression platform to the structural genes of the CO biosynthetic pathway. Candidate genes *SoCPS*, *SoKSL*, *SoHFS*, and *SoCYP76AK6* were identified from an in-house *S. officinalis* transcriptome and expressed individually or in combination directly into *S. officinalis* leaves to assess their native contributions to pathway flux. Gene-specific knockdown in the same system was employed to validate the role of each of the genes which contribute to the metabolite production by subsequent evaluation through transcript and metabolite analysis. Co-expression of the four genes in both *S. officinalis* and *N. benthamiana* provided comparative insights into the limited conversion of CA to CO.

To the best of our knowledge, this is the first study to functionally analyse the CA and CO pathway genes entirely within the native host and to achieve full pathway reconstruction in *N. benthamiana*. Integrating transcriptome analysis with homologous gene reconstruction in the native platform establishes a robust framework for improved production of economically important metabolites.

## 2. Materials and Methods

### 2.1. Plant material, sample collection and methyl jasmonate treatments

*S. officinalis* seeds were germinated in the commercial soil mix and 8-10 leaf staged plants were transferred to larger pots and maintained at the plant containment facility (Bharathiar University, India). The plants were monitored and supplied with proper amount of N:P:K at regular intervals. Well-grown plants of 90-120 days old were used for the experiments. For transcriptome analysis, young leaves were collected, immediately frozen in liquid nitrogen. Tissue-specific studies were conducted by harvesting the root, stem and leaves from healthy plants and snap-freezing them in liquid nitrogen.

For the Methyl Jasmonate (MeJA) induction, 200 µM of MeJA (Sigma Aldrich, USA) was prepared by dissolving 4.65µl of MeJA in 100µl of 100% ethanol and diluted to 200µM with sterile deionized water. Leaves of *S. officinalis* were drenched with MeJA solution, and plants were covered with kiln wrap. Leaf samples were collected at 0, 2, 6, 12, 24 and 48 hours (h) post-treatment. Leaves sprayed with sterile water served as the control. All the experiments were performed in three independent biological replicates; harvested tissues were frozen in liquid nitrogen and stored at – 80°C for further analysis.

### 2.2. *De novo* transcriptome analysis

Leaves from three- to four-month-old *S. officinalis* plants were harvested for RNA sequencing. Total RNA was extracted (n=3) from the leaves using the commercially available Monarch Total RNA miniprep kit (NEB) as per the manufacturer’s instructions. RNA quality and quantity were assessed on a NanoDrop and a Qubit fluorometer, followed by an Agilent TapeStation using high-sensitivity RNA ScreenTape. The RNA samples that passed the quality check were processed for Paired-End (PE) library preparation using the QIAseq Fastselect-rRNA Plant Kit (Qiagen) and the NEBNext Ultra II Directional RNA Library Prep Kit for Illumina (NEB), as per the manufacturer’s instructions. The quality of all the prepared libraries that passed in the quality check step was assessed before sequencing on the Illumina platform.

The sequenced raw data were processed to obtain high-quality concordant reads using Trimmomatic v0.39 and an in-house script to remove adapters, ambiguous reads (reads with unknown nucleotides “N”>5%), and low-quality sequences (reads with more than 10% quality threshold, QV < 25 Phred score). The resulting high-quality (QV>25), paired-end reads were used for de novo assembly of the samples. The high-quality reads were assembled into transcripts using the Trinity de novo assembler (version 2.8.4) with a kmer of 25. The assembled transcripts were further translated into Open Reading Frames (ORF) using TransDecoder (version 5.7.1). Subsequently, the ORF peptide sequences were subjected to Pfam-based Hidden Markov Model (HMM) domain search using HMMER (version 3.4). Both analyses were carried out on Ubuntu under a Linux environment. The search was performed with the Pfam database in order to identify conserved protein domains related to cytochrome P450 (PF00067) and terpene synthases (PF01397 and associated terpene synthase domains).

### 2.3. *In-silico* analysis and Sub-cellular localization studies

*So*KSL, *So*HFS and *So*CYP76AK6 protein sequences were subjected to *in-silico* studies to analyze the conserved regions, active sites, and evolutionary relationships across the orthologous candidates. The orthologous sequences for *So*KSL, *So*HFS and *So*CYP76AK6 were retrieved from the National Center for Biotechnology Information (NCBI) using BLAST algorithm and aligned with MUSCLE algorithm in the MEGA11 software with default parameters. Phylogenetic trees were constructed using the Neighbor Joining (NJ) method in MEGA12 to work out the evolutionary relationships.

The full-length coding sequences of *SoHFS, SoKSL* and *SoCYP76AK6* were amplified without a stop codon and cloned to the pUC19/mCherry (Addgene, USA) vector to generate pUC19/mCherry:*SoHFS,* pUC19/mCherry:*SoKSL,* pUC19/mCherry:*SoCYP76AK6* constructs, respectively. The constructs were mobilized into *Agrobacterium tumefaciens GV3101* using the freeze-thaw method. pUC19/mCherry and pBYR2e3K2Mc-GFP were used as controls. Using needleless syringes, all the *Agrobacterium* strains carrying the constructs were infiltrated into the abaxial side of *Nicotiana benthamiana* leaves. After 5 days, the infiltrated leaf discs were visualized under the confocal laser scanning microscope with a high-sensitivity spectral detector (Olympus FV3000). The maximum excitation and emission wavelengths of mCherry and GFP were 509 and 610 nm, respectively. Fluorescence imaging was performed at 10x magnification, and z-stack images were obtained to observe the subcellular localization of pUC19/mCherry:*So*HFS, pUC19/mCherry:*So*KSL, pUC19/mCherry:*So*CYP76AK6, pBYR2e3K2Mc-GFP, and pUC19/mCherry in *N. benthamiana*.

### 2.4. Development of overexpression and antisense vectors

The full-length coding regions of *SoCPS*, *SoKSL, SoHFS* and *SoCYP76AK6* were amplified from cDNA of *S. officinalis* leaves using PrimeSTAR GXL DNA polymerase (Takara Bio, Japan). The isolated full length coding sequences were cloned to pJET1.2 vector and the plasmids were confirmed by Sanger sequencing. The overexpression and antisense constructs of *SoHFS* were further sub-cloned into the pRI101AN binary expression vector using *Kpn*I and *Bam*HI restriction enzyme sites. The *SoCPS, SoKSL* and *SoCYP76AK6* constructs were cloned to pBI121 vector using infusion cloning (In-Fusion^®^ Snap Assembly Master Mix, Takara Bio, Japan) (**Supplementary figures S5).** Subsequently, the constructs, pBI121:*SoKSL,* pBI121:*SoKSLAS* (knockdown), pRI101 AN:*SoHFS* (overexpression), pRI101 AN:*SoHFSAS* (knockdown), pBI121:*SoCYP76AK6* (overexpression), pBI121:*SoCYP76AK6AS* (overexpression), pBI121:*SoCPS* (overexpression), and pBI121:*EV* (empty vector) were mobilized to *A. tumefaciens* strain GV3101 by freeze thaw method. The primers used in the study were given in the **Supplementary Table S6.**

### 2.5. Transient expression of *SoCPS, SoKSL, SoHFS* and *SoCYP76AK6* constructs

Transient expression studies were performed according to in-house protocols (Revuru et al. 2025). *A. tumefaciens* strains harbouring all the constructs and empty vector controls (pRI101AN, pBI121) were grown overnight in Luria-Bertani (LB) broth (HiMedia, India) with appropriate concentrations of rifampicin, kanamycin and gentamicin. Overnight-grown cultures were pelleted and resuspended in MES [2-(N-morpholino) ethane sulfonic acid] buffer (50 mM MES pH 5.6, 2 mM Na3PO4, 0.5% glucose, 100 μM acetosyringone, Tween20). Consequently, the *Agrobacteria* suspensions were incubated for two hours at 28°C, for the activation of virulence (*vir*) genes. Prior to infiltration, the individual *Agrobacteria* suspensions were further diluted to final O.D600 of 0.2. For the co-infiltrations, the *Agrobacteria* suspensions were mixed accordingly to reach a final O.D600 of 0.2. *S. officinalis* twigs were excised from the 3-month-old healthy plants, and leaves were scratched on the abaxial side with a needleless syringe. The twigs were then placed in an *Agrobacterium* suspension supplemented with 100 µM ascorbic acid (to avoid stress-induced cellular damage) and infiltrated under vacuum for 35 to 40 min in a desiccator. Later, infiltrated *S. officinalis* twigs were kept in a 5% sucrose solution and incubated in the dark for 48 hours. After 48 hours, samples were harvested and processed for gene expression and metabolite analysis. For transient expression in *N. benthamiana*, all four constructs (*SoCPS, SoKSL, SoHFS, SoCYP76AK6*) were diluted to a final concentration of 0.2 and infiltrated into the abaxial side of leaves using a needleless syringe. After 5 days, the leaves were collected for further analysis.

### 2.6. Total RNA isolation and gene expression analysis

Total RNA was isolated from the experimental tissues using the RNeasy Plant Mini kit (Qiagen). RNA quality and quantity were assessed using a spectrophotometer and an Agilent BioTek Take3 Trio microvolume plate. First-strand cDNA was synthesized from 1µg of total RNA using iScript^TM^ cDNA synthesis kit (BIO-RAD, USA) following the manufacturer’s instructions. Real-time quantitative PCR (RT-qPCR) was performed using iTaq Universal SYBR Green Supermix (BIO-RAD, USA) in the CFX Connect Real-time PCR system (BIO-RAD, USA). The primers used for this study are given in **Supplementary Table S6**. All the experiments were performed in three independent biological replicates and with three technical replicates. RT-qPCR conditions were as follows: one cycle at 94°C for 10 min, followed by 40 cycles of 94°C for 15 sec and 58°C for 1 min. *Elongation factor A (EFα)* was used as an endogenous control for normalization. The differences in fold changes of each gene expression were analyzed using the relative quantification 2^-ΔΔCt^ method.

### 2.7. HPLC analysis for the quantification of metabolites

Metabolite extraction and quantification of CO and CA were carried out according to in-house protocols (Revuru et al. 2025). Metabolite analysis was performed with three independent biological replicates. Leaf tissues were ground into a fine powder in a pre-chilled mortar and pestle using liquid nitrogen. 100 mg of the finely ground leaf tissue was transferred into a separate collection tube, and 1ml of 99.5:0.5 v/v methanol (HPLC grade, Merck, USA) and phosphoric acid (HPLC Grade, Sigma-Aldrich, USA) was added. The extracts were vortexed thoroughly and centrifuged in order to remove tissue debris. Clear supernatant was concentrated at room temperature in a Rotavac evaporator (Eppendorf). Finally, the dried extract was dissolved in 100 µL HPLC-grade methanol and filtered through a 0.22 µm membrane filter (Merck, USA). The extracts were subjected to reverse-phase HPLC using an isocratic method. The Mobile phase comprised 65:34.8:0.2 acetonitrile: water: phosphoric acid at a flow rate of 1 mL/min, with a run time of 15 minutes. A C18 reverse-phase column and a Photodiode Array (PDA) detector were used for analysis in the HPLC system (Shimadzu, Lab solutions). CO and CA in the samples were detected at an ultraviolet (UV) wavelength of 230 nanometers (nm) and quantified with authentic standards procured from Sigma-Aldrich, USA.

### 2.8. LC-HRMS analysis

The experimental leaf tissues were grounded into a fine powder using liquid nitrogen and 100 mg of the tissue was collected into separate tubes and 1 ml of methanol was added (LC–MS grade, Merck, USA). The extracts were vortexed vigorously, centrifuged and concentrated at room temperature. The dried extracts were then diluted in 500 μl of LC–MS-grade methanol and filtered through a 0.22 μm membrane filter (Merck, USA). LC–HRMS for the leaf extracts were performed using a coupled LC-HRMS, Exion LC2.0 SCIEX 6600+ TTOF with a heated electrospray ionization source. The column used was an SCIEX C18 column, and the oven temperature was maintained at 30 °C. The mobile phase used was a 0.1% Formic acid + Water (A), 0.1% Formic acid + Acetonitrile (B); the gradient method was as follows: 1 min, 95% A, 5% B; 6 min, 25% A, 75% B; 11 min, 15% A, 85% B; 16 min, 5% A, 95% B; 18 min, 10% A, 90% B; 18.05 min, 95% A, 5% B; and 20 min, 95% A, 5% B. The flow rate was maintained at 0.4 ml/min. The mass spectrometer was run in both negative and positive ion modes with a mass range of m/z 50-550 for TOF MS, and MS/MS with a mass range of m/z 30-550. The analyses were carried out using SCIEX software tool containing NIST (National Institute of Standards and Technology) 2017 as reference library. The detection and identification of the compounds were carried out by preparing a mass library of the *Salvia* derived diterpenes and other compounds, and their relative abundances were calculated by comparing them with EV (empty vector) controls. In the MS^2^ measurements, collision-induced dissociation was kept at 20eV. MS^2^ measurements were performed at m/z values of CO (329.176) and CA (331.191) [M − H] −, with a scan range of m/z 50-550. All the experiments were performed with three independent biological replicates.

### 2.9. Statistical analysis

Three independent biological replicates were taken for each experiment. The data presented are the mean values of three biological and three technical replicates. Statistical significance between experimental samples was assessed using a one-way ANOVA with a multiple-comparison test.

## 3. Results

### 3.1. Comparative phylogenetic analysis reveals that CA and CO pathway genes in *S. officinalis* share homology with related *Salvia* species

In the present study, we validated the biosynthetic roles of *SoCPS, SoKSL, SoHFS,* and *SoCYP76AK6* in CO biosynthesis by expressing them (individually and in combinations) in young *S. officinalis* leaves. Homology and phylogenetic analyses were used initially to confirm the candidate genes in relation to orthologues across *Salvia* species. *So*KSL showed high sequence identity with *S. pomifera, Sp*KSL (96.75%), *S. fruticosa Sf*KSL (98.29%), and *S. rosmarinus Sr*KSL (87%) (**Supplementary Table S1**) and clustered with the kaurene synthases of *S. fruticosa* and *S. pomifera* (**Supplementary Figure S1**). Although KSL sequences had previously been identified in *S. officinalis*, they had not been functionally characterized in a homologous system (Li et al. 2022).

*So*HFS exhibited strong homology with ferruginol synthases from *S. fruticosa* (*Sf*FS, 98%), *S. pomifera* (*Sp*FS, 99%), *S. rosmarinus* (*Sr*HFS, 92%), and *S. miltiorrhiza* (*Sm*FS, 80%) (**Supplementary Table S2**). Phylogenetic analysis placed *SoHFS* in a clade with *Sf*FS and *Sp*FS, while the rosemary and danshen enzymes of *S. miltiorrhiza* occupied distinct branches (**Supplementary Figure S1**), consistent with shared ancestry and catalytic function. Scheler *et al*. (2016) showed that three amino-acid substitutions (positions 301, 303, and 478) in *Sf*FS and *Sr*FS confer the additional ability for ferruginol synthases to further hydroxylate ferruginol at C-11, yielding 11-hydroxyferruginol. *So*HFS carries identical residues at these positions, suggesting similar bifunctional activity (**Supplementary Figure S2**). In contrast, CYP76AH1 (*Sm*FS) lacks the substitutions and cannot perform this conversion; CYP76AH3 substitutes this activity in *S. miltiorrhiza* (Guo et al. 2016).

*So*CYP76AK6, the CYP responsible for conversion of 11-hydroxyferruginol to CA, was found to be most closely related to *S. fruticosa Sf*CYP76AK6, followed by orthologues from *S. rosmarinus*, *S. splendens*, and *S. hispanica* (**Supplementary Figure S1**). It clustered with the *S. fruticosa* CYP76AK6 enzymes that mediate C-20 oxidation in CA formation (Hu et al. 2023). Collectively, these analyses indicate that the CA and CO pathway genes recovered from the *S. officinalis* transcriptome are orthologues of the corresponding genes in *S. fruticosa*, *S. pomifera*, and *S. rosmarinus*.

### 3.2. Gene expression mapping and subcellular localization studies postulated that leaves are the site of CA and CO biosynthesis of *S. officinalis*

CA and CO accumulate preferentially in the young leaves of *S. fruticosa* and *S. rosmarinus*, correlating with the expression of the corresponding biosynthetic genes (Božić et al. 2015; Scheler et al. 2016). Consistent with our earlier findings that the CO cascade is leaf-predominant and modulated by plant age and climate (Revuru et al. 2025), transcript levels of *SoKSL, SoHFS,* and *SoCYP76AK6* were markedly higher in leaves than in roots or stems (**Figure 1B**). All three genes were further induced for a duration of 6h subsequent to methyl jasmonate (MeJA) treatment (**Figure 1B**), aligning with our previous observation that MeJA elevates CO pathway expression in *S. officinalis* (Revuru et al. 2025).

**Figure 1:**
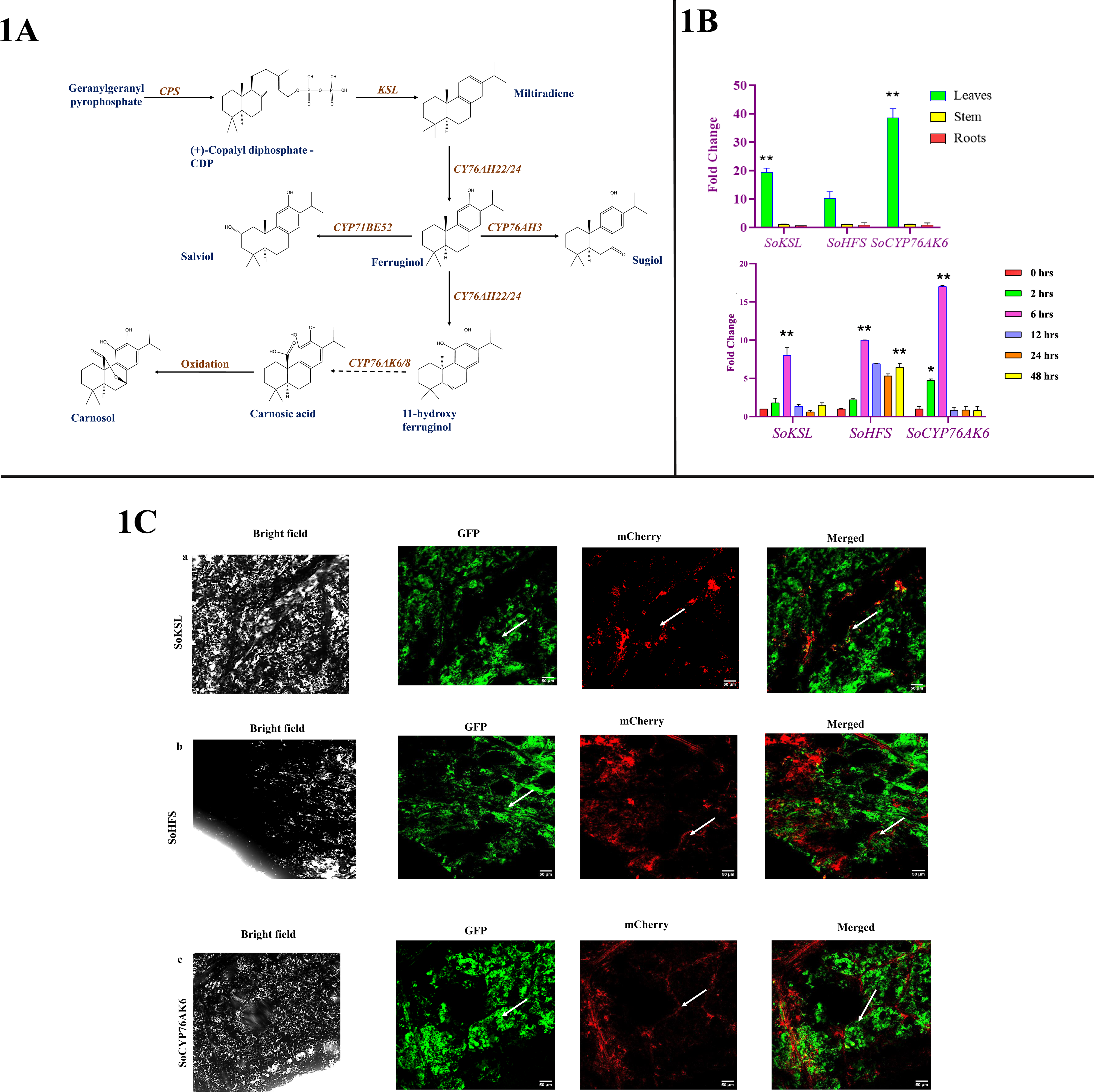
**A**. Schematic illustration of the carnosol and carnosic acid biosynthetic pathway in *S. officinalis.* The biosynthetic pathway begins with conversion of GGPP (geranylgeranyl pyrophosphate) to copalyl pyrophosphate (CP) by the class II terpene synthase copalyl diphosphate synthase (CPS). CP is cyclized to miltiradiene by the class I terpene synthase, kaurene synthase-like (KSL). The backbone miltiradiene is further utilized by the ferruginol synthases (*So*HFS, CYP76AH22/24 to produce 11-hydroxy ferruginol (HFS). CYP76AK6/8 catalyze the final step of carnosic acid formation and it is spontaneously oxidized to carnosol (Scheler et al., 2016). **B**. Tissue-specific expression of *SoKSL SoHFS* and SoCYP76AK6 in leaf, stem and root tissues of *S. officinalis* and methyl Jasmonate (MeJA) induced *SoKSL, SoHFS* and SoCYP76AK6 expression in *S. officinalis* leaves at 0, 2, 6, 12, 24 and 48 hours post treatment **C**. Confocal microscope image analysis of three genes: **a)** from bright field, pBYR:GFP; pUC19:*So*KSL, and merged **b)** from bright field, pBYR:GFP; pUC19:*So*HFS, and merged **c)** from bright field, pBYR:GFP; pUC19: *So*CYP76AK6, and merged.

Subcellular localization of the three enzymes was initially predicted with DeepLoc 2.0. *So*KSL was assigned to the plastids, whereas *So*HFS and *So*CYP76AK6 were predicted to reside in the endoplasmic reticulum (ER) (**Supplementary Figure S3**). To validate these predictions, coding sequences of the respective proteins without stop codons were fused in-frame to the N-terminus of the mCherry tag and transiently expressed in *N. benthamiana* leaves together with a cytosolic GFP marker. Confocal microscopy showed that *So*KSL:mCherry co-localized with the cytosol GFP marker, consistent with the plastid targeting of taxadiene synthase (Li et al. 2019). In contrast, *So*HFS:mCherry and *So*CYP76AK6:mCherry displayed a reticulate pattern distinct from the GFP signal, matching the ER localization. (**Figure 1C, a, b, c; Supplementary Table S6**). These results establish that *So*KSL is plastid-localized while *So*HFS and *So*CYP76AK6 are ER-localized, reflecting the canonical spatial separation of diterpene synthases and CYPs in the CA and CO biosynthetic pathway.

### 3.3. Transient expression of *SoKSL* improved the downstream diterpene biosynthesis

Homologous overexpression of the biosynthetic pathway genes in the native host captures holistic molecular and biochemical dynamics, such as regulatory elements, substrate availability, competitive pathways, and cellular context, that heterologous systems cannot replicate. We therefore established a vacuum-infiltration transient expression system in *S. officinalis* leaves, which has previously been shown to elevate CA and CO upon *SmERF6* expression (Revuru et al. 2025). The same platform was used for *SoKSL*, *SoHFS*, and *SoCYP76AK6*. Overexpression and antisense constructs were introduced into *Agrobacterium* and infiltrated individually or in combinations; samples were then analysed for transcript and metabolite levels (**Supplementary Table S4**).

Transient overexpression of *SoKSL* increased *GGPPS* transcripts 20-fold and the upstream class II synthase *CPS* to 12-fold. Downstream CYP transcripts (*SoHFS* and *SoCYP76AK6*) also elevated upto 20-fold (**Figure 2A**). Antisense *SoKSL* did not alter *GGPPS* or *CPS* levels but reduced *SoHFS* and *SoCYP76AK6* transcripts (**Figure 2A**). Metabolite analysis confirmed the transcriptional response: *SoKSL* overexpression produced a 13-fold increase in CO relative to empty-vector controls, while knockdown strongly decreased both CA and CO (**Figure 2B; Supplementary Figure S6; Supplementary Table S4**).

**Figure 2:**
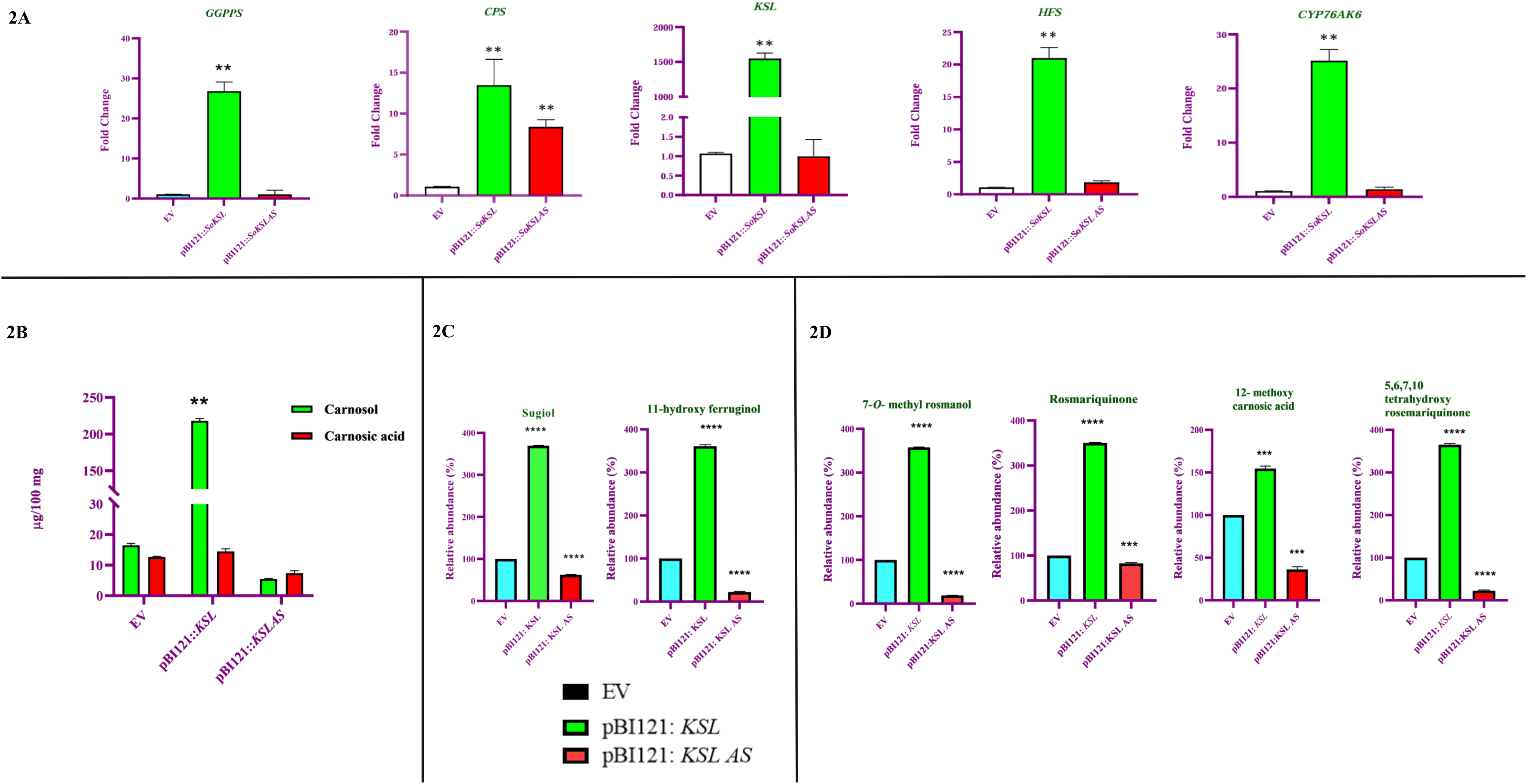
Relative expression levels of CO biosynthetic pathway genes and HPLC quantification of CO and CA and LC-HRMS analysis in the *S. officinalis* leaves infiltrated with pRI101AN:*SoKSL* and pRI101AN:*SoKSLAS*. **A**. Relative expression of CO biosynthetic pathway genes in empty vector (EV), pBI121: *SoKSL* and pBI121: *SoKSLAS* in the infiltrated leaves. Elongation factor (*EFα*) was used as an internal reference gene for normalization. Relative gene expression levels EV control was set to 1. **B**. HPLC quantification of CO and CA in the *S. officinalis* leaves infiltrated with pBI121: *SoKSL* and pBI121: *SoKSLAS*. **C**. LC-HRMS analysis of ferruginol derivatives of *S. officinalis* leaves infiltrated with pBI121: *SoKSL* and pBI121: *SoKSLAS*. **D.** CO/CA derivatives of *S. officinalis* leaves infiltrated with pBI121: *SoKSL* and pBI121: *SoKSLAS*.

### 3.4. Overexpression of *SoKSL* improved ferruginol flux toward sugiol and other CA derivatives

LC-HRMS profiling worked out in the present study examined the flux into competing branches and the metabolic fate of CA and CO. Detected compounds included ferruginol derivatives (salviol, sugiol, 11-hydroxyferruginol) and CA/CO derivatives (rosmariquinone, 12-methoxy carnosic acid, 7-*O*-methyl rosmanol, rosmanol, rosmadial, galdosol, 5,6,7,10-tetrahydroxyrosemariquinone, rosmaridiphenol, and 11,12-di-*O*-methylisorosmanol). In *SoKSL* overexpressing leaves, sugiol levels were found to be improved to the tune of 370% and 11-hydroxyferruginol to 358% as compared to the respective controls; in contrast, expression levels of both declined in antisense lines (**Figure 2C; Supplementary Table S5**). Oxidised CA derivatives likewise increased: rosmariquinone (351%), 12-methoxy carnosic acid (153%), 7-*O*-methyl rosmanol (358%), and 5,6,7,10-tetrahydroxyrosemariquinone (363%). Knockdown reduced these metabolites substantially (rosmariquinone 82%, 12-methoxy carnosic acid 39%, 7-*O*-methyl rosmanol 19%, 5,6,7,10-tetrahydroxyrosemariquinone 24%) (**Figure 2D; Supplementary Table S5**). Thus, *SoKSL* appears to function as a key metabolic checkpoint. Overexpression of *So*KSL readily supplies miltiradiene to ferruginol synthases, and the abundant ferruginol levels in *Salvia* leaves feed downstream pathways, including CO, sugiol, and other derivatives. In contrast, antisense suppression reduced downstream CYP expression and metabolite accumulation.

### 3.5. Homologous overexpression of *SoHFS* improved carnosol levels in *S. officinalis* leaves

The function of *SoHFS* was confirmed by homologous overexpression and antisense suppression in 3–4-month-old *S. officinalis* leaves. Forty-eight hours after infiltration, transcript levels of *GGPPS*, *CPS*, and *KSL* increased 4-fold, 10-fold, and 100-fold, respectively, while *CYP76AK6* rose 4-fold (**Figure 3A**). HPLC analysis showed a 2-fold increase of CO, relative to empty-vector controls (**Figure 3B; Supplementary Figure S6; Supplementary Table S4**). Antisense mediated knockdown depleted *SoHFS* and *CYP76AK6* transcripts without affecting the expression of upstream genes (*GGPPS*, *CPS*, *KSL*) (**Figure 3A**) and reduced both CA and CO contents (**Figure 3B; Supplementary Figure S6; Supplementary Table S4**), supporting a direct role for *SoHFS* in CO biosynthesis.

**Figure 3:**
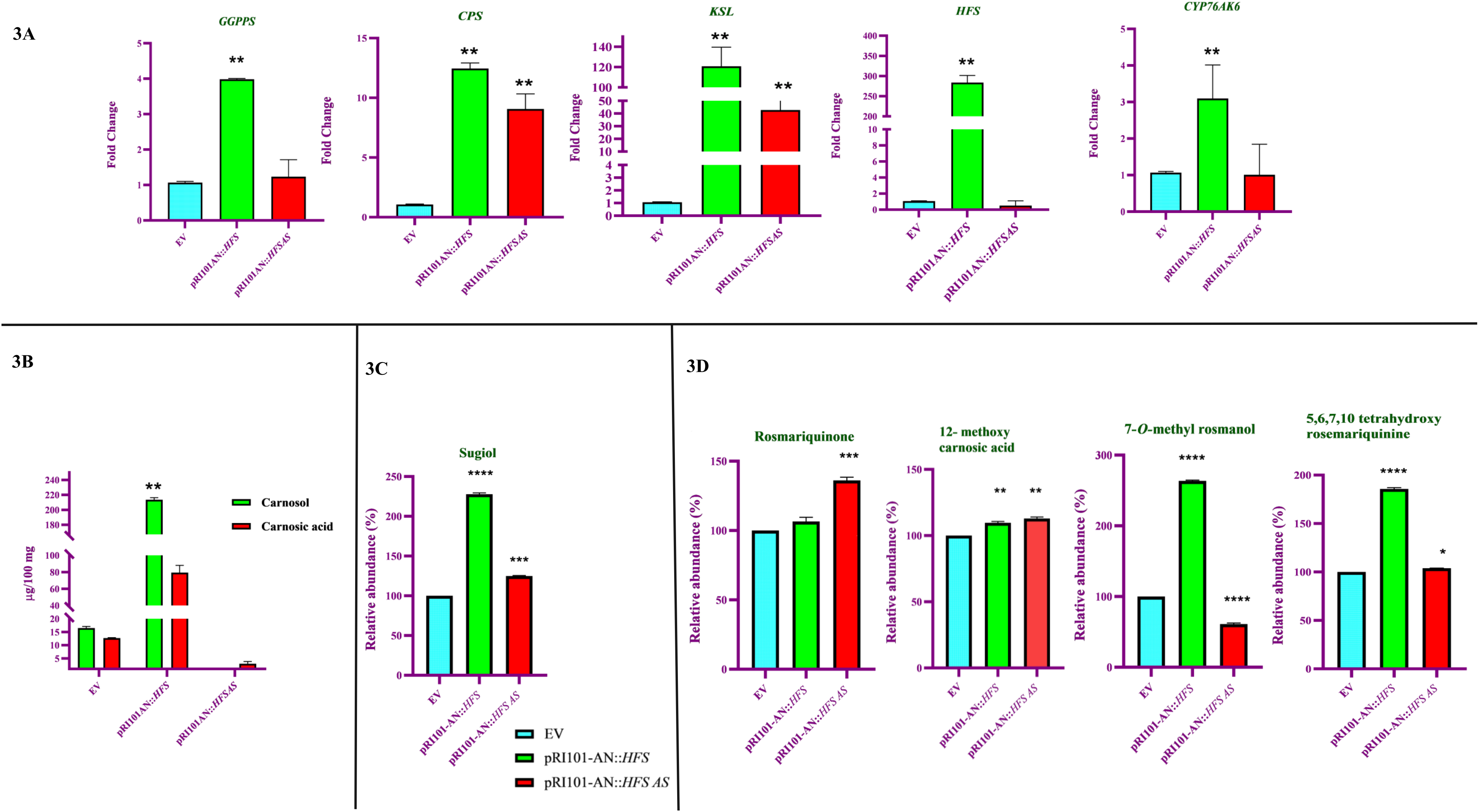
Relative expression levels of CO biosynthetic pathway genes and HPLC quantification of CO and CA and LC-HRMS analysis in the *S. officinalis* leaves infiltrated with pRI101AN: *SoHFS* and pRI101AN: *SoHFSAS*. **A**. Relative expression of CO biosynthetic pathway genes in empty vector (EV), pRI101AN:*SoHFS* and pRI101AN:*SoHFSAS* in the infiltrated leaves. Elongation factor (*EFα*) was used as an internal reference gene for normalization. Relative gene expression levels EV control was set to 1. **B**. HPLC quantification of CO and CA in the *S. officinalis* leaves infiltrated with pRI101AN: *SoHFS* and pRI101AN: *SoHFSAS*. **C**. LC-HRMS analysis of ferruginol derivatives of *S. officinalis* leaves infiltrated with pRI101AN: *SoHFS* and pRI101AN: *SoHFSAS*. **D**. CO/CA derivatives of *S. officinalis* leaves infiltrated with pRI101AN: *SoHFS* and pRI101AN: *SoHFSAS*.

### 3.6. *SoHFS* overexpression improved sugiol levels in garden sage leaves

LC-HRMS profiling of the diterpene network showed that the sugiol content was increased to 229% as compared to control levels in *SoHFS*-overexpressing leaves, while the content of 11-hydroxyferruginol and salviol remained relatively low. In antisense samples, only sugiol (125%) was detected; salviol and 11-hydroxyferruginol fell below the detection limit (**Figure 3C**; **Supplementary Table S5**). Among CA derivatives, 7-*O*-methyl rosmanol (264%) and 5,6,7,10-tetrahydroxyrosemariquinone (187%) were elevated in overexpression lines, whereas rosmariquinone, 12-methoxy carnosic acid, and 5,6,7,10-tetrahydroxyrosemariquinone contents were found to be unaltered (**Figure 3D; Supplementary Table S5**).

Homologous overexpression and antisense silencing of *SoHFS* showed transcript patterns similar to those observed for *SoKSL*: all pathway genes were upregulated upon overexpression, while antisense leaves showed elevated upstream transcripts (GGPPS, CPS, KSL) but reduced downstream *CYP76AK6* expression. Metabolite profiling indicated that increased flux towards CA- and CO-related derivatives occurred in overexpression lines. These results pinpoint *SoHFS* as a functional CYP candidate in the CA and CO pathway of *S. officinalis*.

### 3.7. Introduction of *SoCYP76AK6* diverted flux toward CO biosynthesis by shunting competitive pathways

CYP76AK6, previously characterised in *S. rosmarinus*, *S. pomifera*, and *S. fruticosa*, is known to perform sequential C-20 oxidations of 11-hydroxyferruginol to carnosaldehyde and then to carnosic acid. Transient overexpression of *SoCYP76AK6* in young *S. officinalis* leaves elevated the pathway transcripts with the indicated quantum of expression levels: *GGPPS* (17-fold), *CPS* (31-fold), *KSL* (16-fold), and *HFS* (15.9-fold). Antisense expression was found to strongly suppress the entire cascade (**Figure 4A**). Metabolite levels was observed to rise correspondingly: CA increased 35.75-fold and CO 2.42-fold as compared to empty-vector controls, while both declined in antisense lines (**Figure 4B; Supplementary Table S4**). Overexpression also reduced the level of sugiol, indicating diversion of ferruginol away from this competitive branch; in addition, knockdown was observed to increase the level of sugiol (**Supplementary Table S4**).

**Figure 4:**
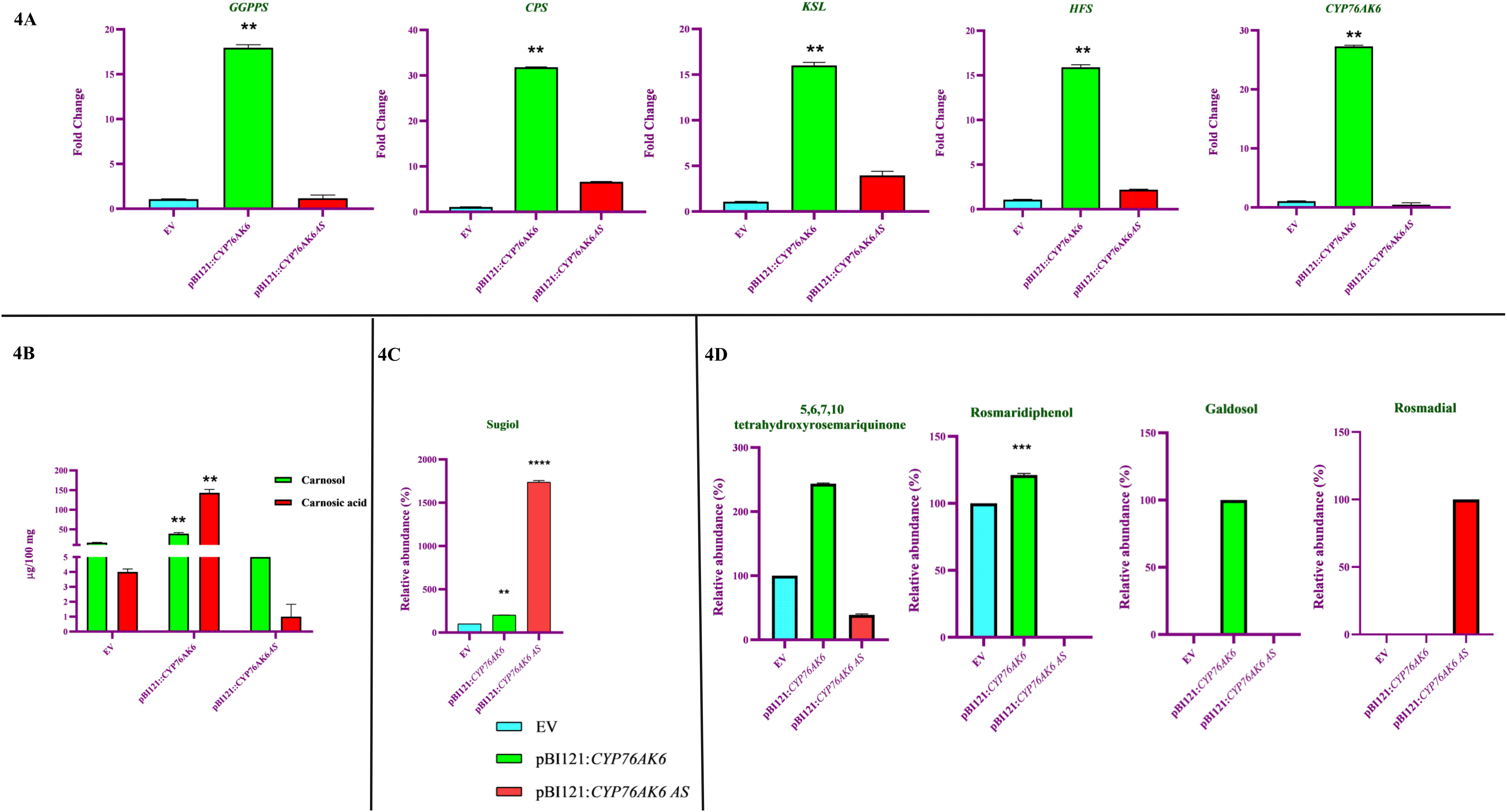
Relative expression levels of CO biosynthetic pathway genes and HPLC quantification of CO and CA and LC-HRMS analysis in the *S. officinalis* leaves infiltrated with pBI121:*CYP76AK6*; pBI121:*CYP76AK6AS*. **A**. Relative expression of CO biosynthetic pathway genes in empty vector (EV), overexpression and antisense constructs in the infiltrated leaves. Elongation factor (*EFα*) was used as an internal reference gene for normalisation. Relative gene expression levels in the EV control were set to 1. **B**. HPLC quantification of CO and CA in the *S. officinalis* leaves infiltrated with pBI121:*CYP76AK6*; pBI121:*CYP76AK6AS*. **C**. LC-HRMS analysis of ferruginol derivatives of *S. officinalis* leaves infiltrated with pBI121:*CYP76AK6*; pBI121:*CYP76AK6AS*. **D**. CO/CA derivatives of *S. officinalis* leaves infiltrated with pBI121:*CYP76AK6*; pBI121:*CYP76AK6AS*.

### 3.8. *SoCYP76AK6* overexpression suppressed competitive pathways and directed ferruginol toward CO biosynthesis

In *SoCYP76AK6* overexpressing leaves, level of sugiol (202%), 5,6,7,10-tetrahydroxyrosemariquinone (244%), and rosmaridiphenol (122%) was found to increase as compared to respective controls, and the CO derivative galdosol became detectable. Antisense leaves showed a sharp rise in sugiol (1719%), confirming that loss of CYP76AK6 redirects ferruginol into competing routes (**Figure 4C Figure 4D; Supplementary Table S5**). In an overall assessment, it can be inferred that transcript abundance of *KSL*, *HFS*, and *CYP76AK6* declined stepwise from overexpression as compared to antisense conditions. In contrast, flux into CA/CO derivatives (including galdosol and rosmaridiphenol) and into sugiol was modulated in opposite directions when subjected to the two treatments.

### 3.9. Combinatorial overexpression of CO biosynthetic cascade genes modulated the diterpene network in *S. officinalis*

In the present study, observations indicated that co-infiltration of overexpression or antisense constructs enabled functional characterization of the pathway modules. Simultaneous overexpression of *SoKSL* and *SoHFS* raised *GGPPS* 15-fold while *CPS* remained largely unchanged; antisense co-expression elevated *CPS* 14-fold (**Figure 5A**). Transcripts of *SoKSL*, *SoHFS*, and *CYP76AK6* increased 500-fold, 25-fold, and 7-fold, respectively, and the antisense constructs depleted them significantly (**Figure 5A**). The dual module elevated CA 13-fold and CO 10-fold, respectively; the level of both metabolites declined under antisense conditions (**Figure 5B; Supplementary Table S4**). Sugiol rose to 273% as compared to the control levels in the overexpression pair, whereas antisense leaves showed a marked increase in salviol (1118%). CA derivatives rosmariquinone (31%), 7-*O*-methyl rosmanol (200%), and 5,6,7,10-tetrahydroxyrosemariquinone (331%) were also found to be relatively high in the dual overexpression lines (**Figure 5C**; **Figure 5D; Supplementary Table S5**).

**Figure 5:**
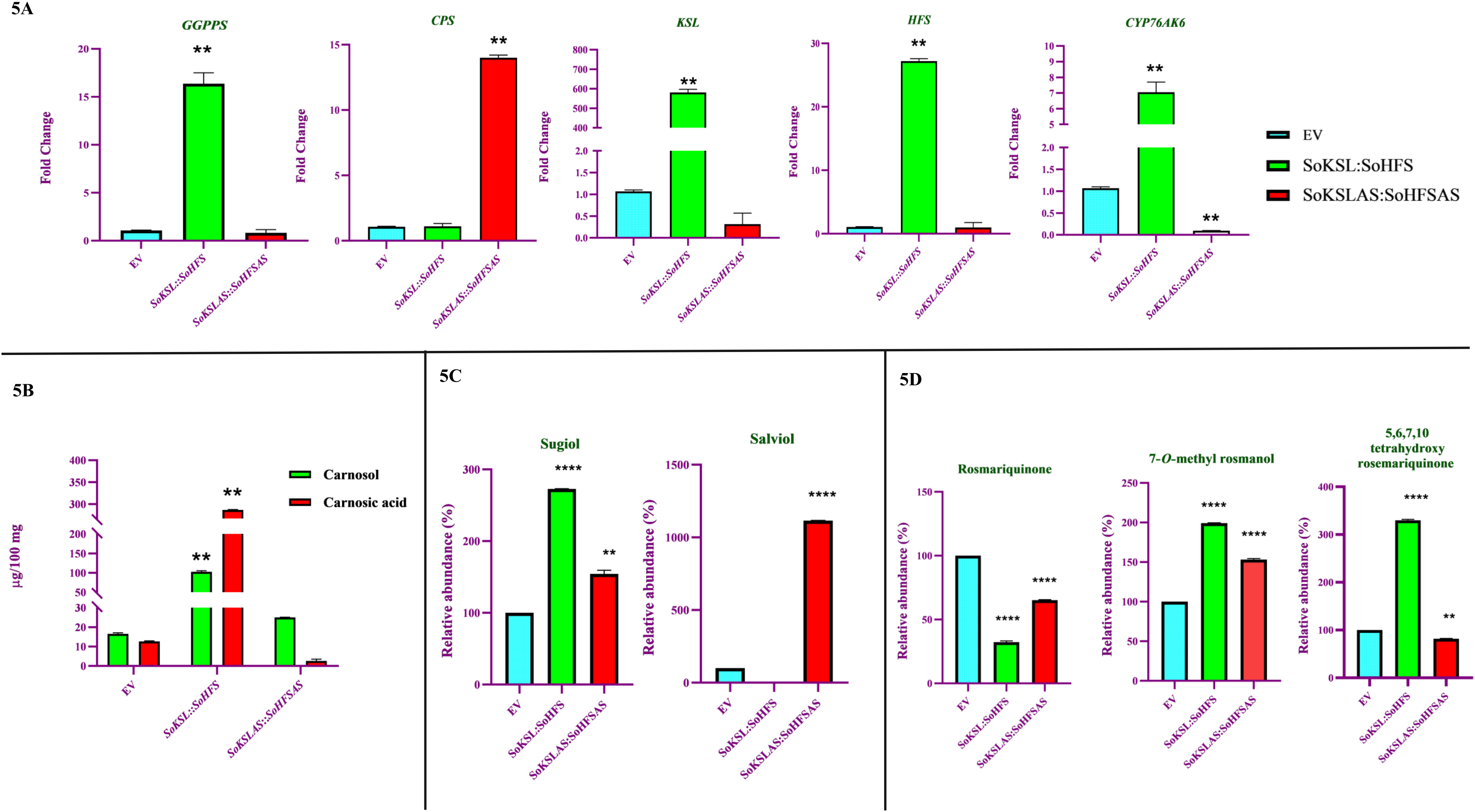
Relative expression levels of CO biosynthetic pathway genes and HPLC quantification of CO and CA and LC-HRMS analysis in the *S. officinalis* leave co-infiltrated with *SoKSL:SoHFS*; *SoKSLAS:SoHFSAS*. **A**. Relative expression of CO biosynthetic pathway genes in empty vector (EV), overexpression and antisense constructs in the infiltrated leaves. Elongation factor (*EFα*) was used as an internal reference gene for normalisation. Relative gene expression levels in the EV control were set to 1. **B**. HPLC quantification of CO and CA in the *S. officinalis* leaves infiltrated with *SoKSL:SoHFS*; *SoKSLAS:SoHFSAS*. **C**. LC-HRMS analysis of ferruginol derivatives of *S. officinalis* leaves infiltrated with *SoKSL:SoHFS*; *SoKSLAS:SoHFSAS*. **D**. CO/CA derivatives of *S. officinalis* leaves infiltrated with *SoKSL:SoHFS*; *SoKSLAS:SoHFSAS*.

Co-expression of the three-gene module (*SoKSL*:*SoHFS*:*SoCYP76AK6*) increased *KSL* (63-fold), *HFS* (8.6-fold), and *CYP76AK6* (2-fold) transcripts, while antisense co-expression suppressed the cascade **(Figure 6A**). CA rose 99.75-fold and CO 2.75-fold as compared to empty-vector controls; both showed significant drop which was found to be below detection limits in the antisense leaves (**Figure 6B; Supplementary Table S4**). LC-HRMS revealed elevated ferruginol derivatives (salviol 1000%, sugiol 1435%, 11-hydroxyferruginol 1109%) and CA/CO derivatives (12-methoxy carnosic acid 122%, rosmanol 408%, rosmadial 275%, 5,6,7,10-tetrahydroxyrosemariquinone 1720%, rosmaridiphenol 995%, 11,12-di-*O*-methylisorosmanol 740%). Many of these metabolites were undetectable in antisense samples (**Figure 6C**; **Figure 7D; Supplementary Table S5**).

**Figure 6:**
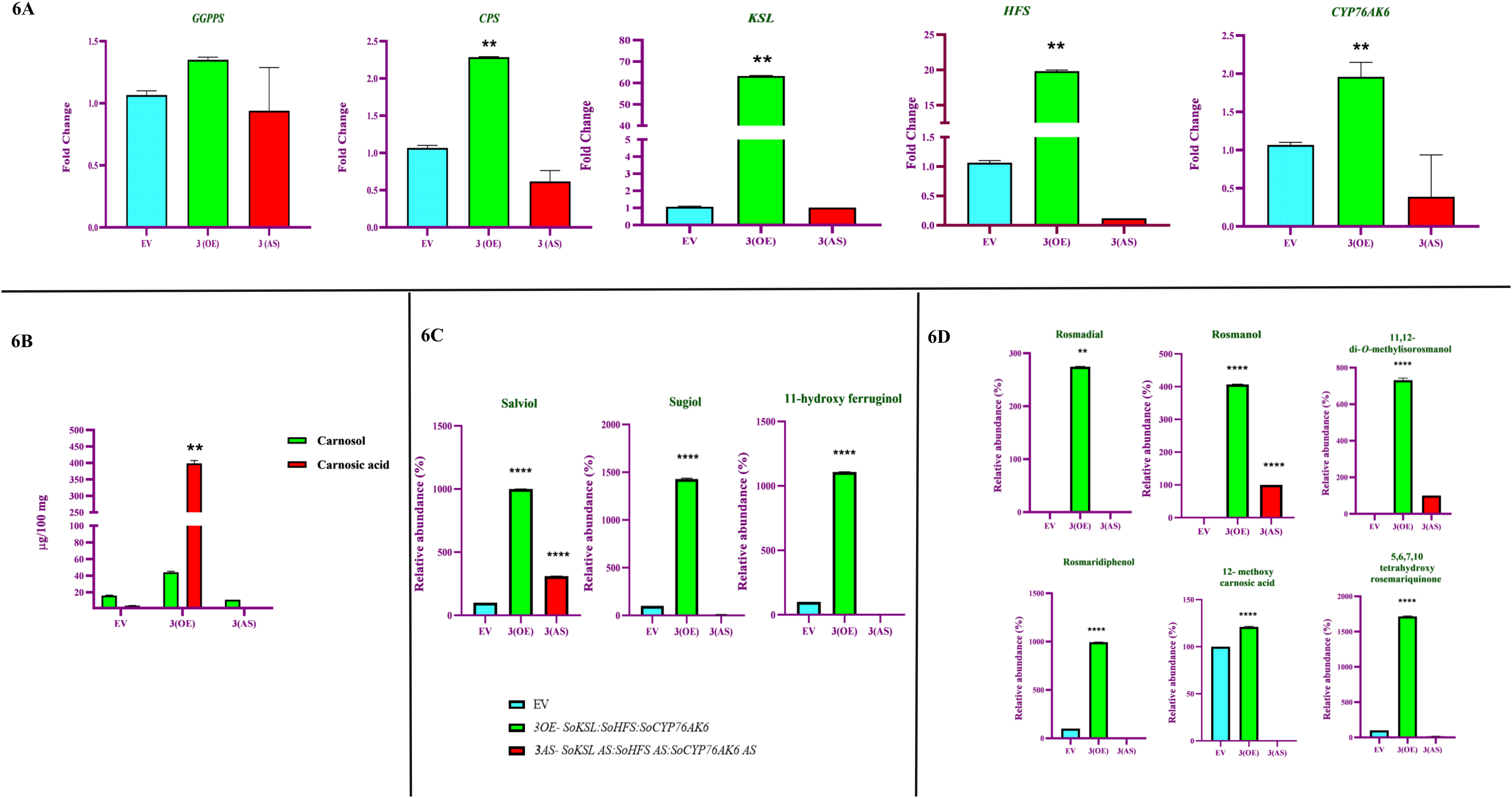
Relative expression levels of CO biosynthetic pathway genes and HPLC quantification of CO and CA and LC-HRMS analysis in the *S. officinalis* leaves co-infiltrated with *SoKSL:SoHFS:SoCYP76AK6*; *SoKSLAS:SoHFSAS:SoCYP76AK6AS*. **A.** Relative expression of CO biosynthetic pathway genes in empty vector (EV), overexpression and antisense constructs in the infiltrated leaves. Elongation factor (*EFα*) was used as an internal reference gene for normalization. Relative gene expression levels EV control was set to 1. **B**. HPLC quantification of CO and CA in the *S. officinalis* leaves infiltrated with *SoKSL:SoHFS:SoCYP76AK6*; *SoKSLAS:SoHFSAS:SoCYP76AK6AS*. **C**. LC-HRMS analysis of ferruginol derivatives of *S. officinalis* leaves infiltrated with *SoKSL:SoHFS:SoCYP76AK6*; *SoKSLAS:SoHFSAS:SoCYP76AK6AS*. **D**. CO/CA derivatives of *S. officinalis* leaves infiltrated with *SoKSL:SoHFS:SoCYP76AK6*; *SoKSLAS:SoHFSAS:SoCYP76AK6AS*.

**Figure 7:**
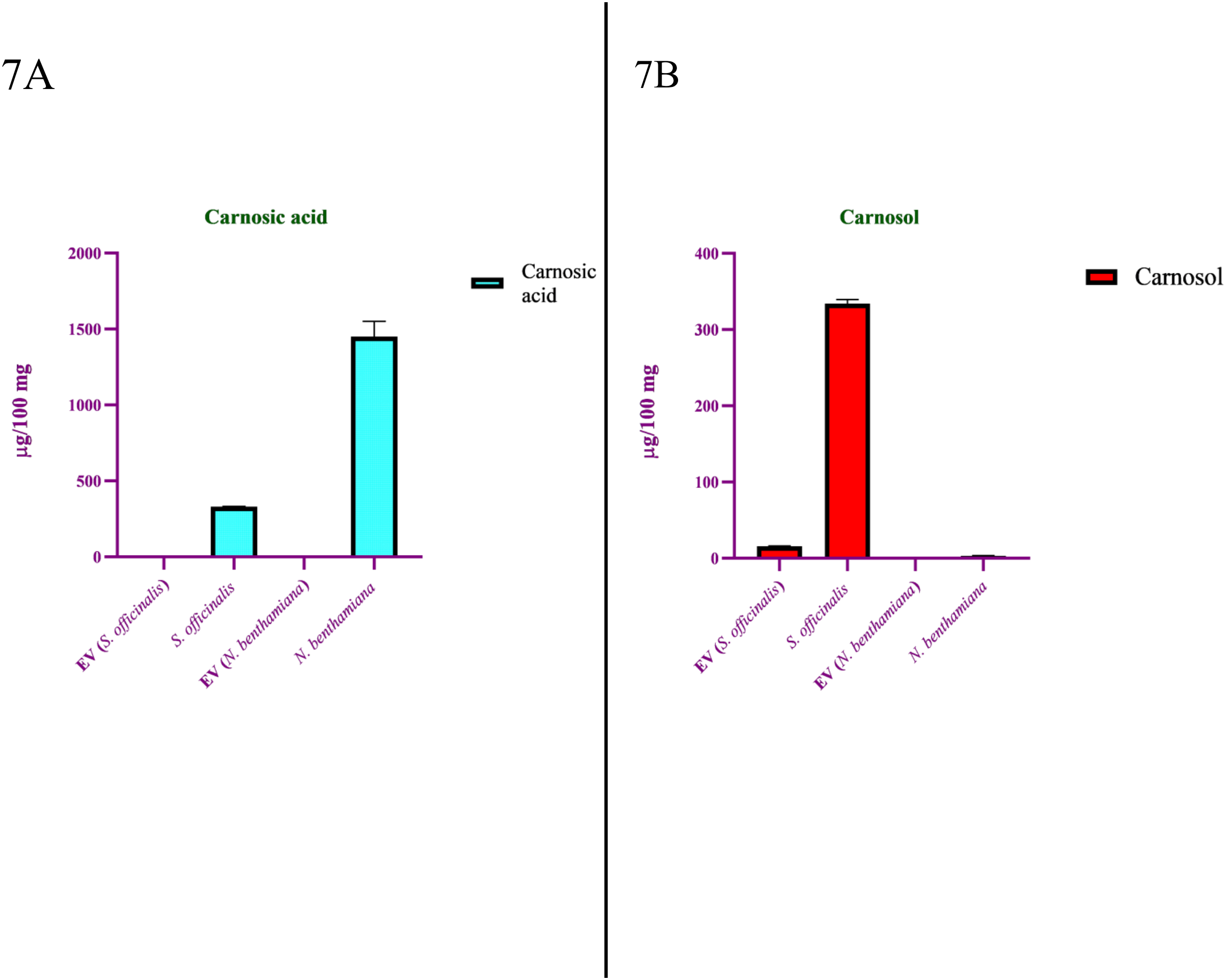
**A.** HPLC quantification of CA in the *S. officinalis* and *N. benthamiana* leaves infiltrated with *SoCPS:SoKSL:SoHFS:SoCYP76AK6*. **B.** HPLC quantification of CO in the *S. officinalis* and *N. benthamiana* leaves infiltrated with *SoCPS:SoKSL:SoHFS:SoCYP76AK6*

### 3.10. Heterologous expression in *N. benthamiana* yielded lower CO than homologous overexpression

Previous studies reconstituted the CA and CO pathway up to ferruginol biosynthesis and achieved full pathway reconstruction mainly in yeast using gene sets from rosemary, *S. fruticosa*, and *S. pomifera* (Scheler et al. 2016). Transient expression in *N. benthamiana* is known to commonly lead to accumulation of the pathway intermediates (Božić et al. 2015; Scheler et al. 2016; Ignea et al. 2016). In the present study, co-infiltration of the four pathway genes in *N. benthamiana* resulted in the production of significantly higher levels of CA (1550 µg/100 mg leaf tissue) but only minimal level of CO (3 µg/100 mg). In contrast, co-infiltration of the same four genes in the native *S. officinalis* system yielded substantial amounts of both CA (330 µg/100 mg) and CO (80 µg/100 mg (**Figure 7A and 7B; Supplementary Table S4; Supplementary Figure S8**). Pathway intermediates frequently accumulate in *N. benthamiana* when reconstruction is incomplete or when the heterologous cellular environment lacks supporting factors, as illustrated by the preferential accumulation of taxadiene over taxadiene-5α-ol in the Taxol pathway (Li et al. 2019). The high CA-to-CO ratio observed in the present study possibly reflects incomplete reconstitution of the full *S. officinalis* gene set, due to the lack of native cellular context and accessory enzymes in *N. benthamiana* which might possibly limit the expression levels.

## 4. Discussion

### 4.1. Conservation of the CA and CO genetic cascades in *S. officinalis* with its related *Salvia* species

*S. officinalis* is a well-known ornamental and culinary herb, and it is cultivated in different parts of the world for its herbage that is rich in mono-, sesqui-, and diterpenes (Sharma et al. 2020). Among these terpenes, CO and CA are abietane-type diterpenes recognized as food additives by various international agencies because of their antioxidant and anticancer properties (Birtić et al. 2015). Nevertheless, these compounds are known to accumulate only at low levels in the plant, posing challenges for large-scale extraction and thereby limiting industrial feasibility and applications. In order to overcome this bottle neck, functional validation and overexpression of pathway genes in the native plant system is found to be a sustainable strategy to improve the metabolite production. To understand the terpene network in *S. officinalis*, we performed RNA-Seq on leaves and mined the assembled data for TPS and CYP candidates. Our search identified 91 CYPs and 12 full-length TPS sequences (Unpublished data). In the present study, we also refined our search and identified putative *So*KSL, *So*HFS and *So*CYP76AK6 sequences with the indication of their possible role in CO biosynthesis (**Figure 1A**). Although previous studies have validated the function of the diterpenoid biosynthetic network in heterologous microbial systems such as yeast, the *in planta* regulation of this network in *Salvia* remains poorly understood. We have analyzed the coordinated influence of *SoHFS*, *SoKSL* and *SoCYP76AK6* towards the carnosol biosynthetic pathway through overexpression and antisense constructs following the heterologous reconstruction of genetic cascades of CA and CO in *N. benthamiana*.

Interestingly, phylogenetic analysis undertaken in the present study in relation to *So*KSL, *So*HFS and *So*CYP76AK6 confirmed their greater sequence similarity to *S. fruticosa*, *S. pomifera*, and previously reported *S. officinalis* sequences (Brückner et al. 2014; Li et al. 2022) **(Supplementary Figure S1, Supplementary Table S1 and S2).** The activity of HFS was determined by three amino acid residues that differed from those of ferruginol synthase, as shown in our multiple sequence alignment (Scheler et al. 2016) (**Supplementary Figure S2).** The phylogenetic analysis showed that the genetic cascades involved in CA and CO biosynthesis in *S. officinalis* are closely related to those of *S. rosmarinus*, *S. pomifera* and *S. fruticosa*. The core biosynthetic machinery of *So*KSL, *So*HFS and *So*CYP76AK6 shows high similarity with their orthologs from these related species, indicating strong sequence conservation across the CA and CO producing lineages. It is inferred that these genes are organized as diterpene biosynthetic gene clusters in the genomes of related *Salvia* species. Such clustering facilitates coordinated expression and functional co-evolution of the TPS–CYP modules. (Božić et al. 2015; Scheler et al. 2016; Ignea et al. 2016; Li et al. 2022; Han et al. 2023; Thashanamoorthi et al. 2026).

### 4.2. Leaf tissues as the regulatory niche for CA and CO biosynthesis in *S. officinalis*

*Salvia* leaves are known to be a rich source of diterpenes; CA and CO fractions were found in leaf chloroplasts, and their derivatives were found in organelles such as the endoplasmic reticulum and other organelles (Munné-Bosch et al. 2001). The tissue-specific and methyl jasmonate-induced expression of *So*KSL, *So*HFS, and *So*CYP76AK6 is found to be consistent with our earlier results; the CO biosynthetic cascades were more highly expressed in the leaves **(Figure 1B).** Sequentially, methyl jasmonate activates the CO biosynthetic pathway and increases the expression of CO biosynthetic genes after a 6-hour induction (Revuru et al. 2025). The 6-hour induction of CO biosynthetic genes is consistent with secondary metabolite pathway induction in comparable systems (Pauwels et al. 2008) **(Figure 1B**). Similarly, Munné-Bosch et al. (2001) reported that CA was detected only in the leaves of rosemary.

Plant diterpene synthases are typically localized in plastids. For example, taxadiene synthase, a class I diterpene synthase in the taxol biosynthetic pathway, is directed to the chloroplast by an N-terminal transit peptide. Similarly, *So*KSL contains a chloroplast transit peptide and is expressed in the plastids (**Figure 1C, a; Supplementary Figure S4**). Plant CYPs are ER-anchored enzymes that play a central role in generating plant diterpene diversity through oxidative tailoring of hydrocarbon scaffolds. In the taxol biosynthetic pathway, localization studies have confirmed that the relevant CYPs reside on the ER. Similarly, CYPs involved in CA and CO biosynthesis, including *So*HFS and *So*CYP76AK6, is known to possess N-terminal signal peptides and transmembrane domains consistent with ER anchoring. When these CYPs were fused to mCherry at their N-termini and transiently expressed, the fusion proteins showed a distribution distinct from the cytosolic control pBYR-GFP (**Figure 1C, a, b, c; Supplementary Figure S4**). Since the upstream diterpene synthases are plastid-localized, the hydrophobic diterpene intermediates are presumed to move from the plastid to the ER, where the membrane-bound CYPs can access them. This exchange at sub-cellular level likely occurs via membrane contact sites, possibly through hemi-fusion of the outer leaflets of the plastid outer membrane and the ER (Li et al. 2019; Wang et al. 2023).

### 4.3. *S. officinalis* genes modulated the CO content through transient overexpression and antisense approaches

Classical sense and antisense approaches have proven effective for the functional characterization of genes involved in plant secondary metabolism. This has been successfully demonstrated for gibberellin accumulation in Citrus (Fagoaga et al. 2007) and for triptolide and celastrol accumulation in *Tripterygium wilfordii* (Wang et al. 2018). Similarly, in the present study, the functional roles of genes*, SoKSL, SoHFS* and *SoCYP76AK6* in the CA and CO biosynthetic pathway were characterized through both single and combinatorial overexpression and antisense approaches in *S. officinalis*.

The yield of CO was successfully improved in its homologous system (*S. officinalis*) using an in-house developed transient expression system. Building on earlier work, stable overexpression lines reached 400 µg/100 mg CO, and in the current study the highest CO content observed across all experiments was 218 µg/100 mg (**Supplementary Table S4**; Revuru et al. 2025).

Single-gene overexpression of *SoKSL* and *SoHFS* alone in *S. officinalis* leaves markedly increased relative transcript abundance (1500-fold for *KSL* and 250-fold for *HFS*) and upregulated the entire CO biosynthetic cascade. The individual overexpression also showed comparable CO accumulation patterns, wherein 218.46 µg/100 mg of leaf tissue accumulated in *SoKSL*-overexpressing leaves and 213.5 µg/100 mg in *SoHFS*-overexpressing leaves (**Supplementary Table S4; Figure-2A,2B; Figure 3A, 3B**). Overexpression of *SoCYP76AK6* also upregulated CO pathway genes and increased carnosol accumulation to 38.9 µg/100 mg (2.75-fold) when compared to respective controls. However, final product accumulation was significantly lower as compared to *So*KSL and *So*HFS overexpression. Furthermore, co-infiltration of overexpression constructs further enhanced CO levels: *SoKSL:SoHFS* reached 102.60 µg/100 mg (6.38-fold), while *SoKSL:SoHFS:SoCYP76AK6* reached 44 µg/100 mg (2.75-fold) as compared to controls. This is consistent with the overexpression of biosynthetic pathway gene cascades in tanshinone biosynthesis (Wei et al. 2020; Li et al. 2023). Further, these data point out that individual gene expression is superior to the combinatorial expression for CO biosynthesis in *S. officinalis* (**Figures 4B**; **Figure 5B**; **Figure 6B; Supplementary Table S4**).

Antisense-mediated suppression has long been used to block target gene expression and study gene function in plants (Ecker et al. 1986). In the present study, antisense constructs pBI121: *SoKSLAS*, pRI101-AN:*SoHFSAS* and pBI121:*SoCYP76AK6AS*, when infiltrated individually or in combination into *S. officinalis* leaves, significantly reduced CA and CO accumulation and lowered the transcript abundance of the targeted genes. Interestingly, transcript levels of upstream pathway genes were elevated in most antisense individual lines (**Figures 2-6; Supplementary Table S4**). These results demonstrate that antisense targeting of the enzymes, both individually and in combination, effectively suppressed downstream product formation and confirmed the functional roles of *SoKSL*, *SoHFS* and *SoCYP76AK6* in the CA and CO biosynthetic pathway in *S. officinalis*.

### 4.4. CO biosynthetic cascade modulated the diterpene network in *S. officinalis*

Through both overexpression and antisense strategies, metabolic flux was redirected within the pathway, resulting in elevated accumulation of CA, CO and their related derivatives. Ferruginol have been shown to serve as a key intermediate in the biosynthesis of the various diterpenes including, CA and CO in *S. officinalis*. We therefore analysed the major ferruginol derived metabolites, sugiol, salviol, and 11-hydroxyferruginol across all the transient lines which were employed in the present study.

Consistent with previous reports, ferruginol is converted to salviol by CYP71BE52, to sugiol by CYP76AH3, and to 11-hydroxyferruginol by hydroxyferruginol synthase (HFS; CYP76AH22/24) (Guo et al. 2016; Ignea et al. 2016; Scheler et al. 2016). Among the CO-pathway overexpression lines, sugiol was the predominant ferruginol derivative, followed by 11-hydroxyferruginol and salviol. Sugiol accumulation was observed to be the highest in the three-gene overexpression line (*SoKSL:SoHFS:SoCYP76AK6*) (**Figure 6C**), reaching 1000.28% relative abundance, and was undetectable in the *SoCYP76AK6* antisense line, indicating a possible diversion of metabolic flux away from this branch (**Figure 4C**). Similarly, 11-hydroxyferruginol (358.29%) and salviol (1000.28%) were found to be highly elevated in the three-gene overexpression line. Put together, these observations suggest that simultaneous overexpression of *SoKSL, SoHFS*, and *SoCYP76AK6* may establish a transient metabolic channel that enhances ferruginol-derivative accumulation, further supporting the functional involvement of these genes in the CO biosynthetic pathway (**Figures 6C**) (Gutensohn et al. 2025).

CA and CO derived compounds also displayed distinct accumulation patterns across the transient lines. Rosmariquinone, a major CA/CO-related product previously reported in *Salvia* species, was elevated in all single-gene overexpression lines (*SoKSL, SoHFS, and SoCYP76AK6*), with the highest abundance in *SoKSL* (**Figures 2D, 3D, and 4D**) (Hall et al. 1998). 12-Methoxy carnosic acid, previously identified in *S. fruticosa*, accumulated preferentially in the *SoKSL, SoHFS*, and three-gene overexpression lines, again with the highest increase in *SoKSL* (**Figures 2D, 3D, and 6D**) (Exarchou et al. 2015). The oxidised derivative 7-*O*-methyl rosmanol was significantly abundant in the *SoKSL, SoHFS,* and *SoKSL:SoHFS* lines, peaking in *SoKSL* (**Figures 2D, 3D, and 5D**).

The highly oxidised product, namely, 5,6,7,10-tetrahydroxyrosemariquinone was detected in all the overexpression- and antisense- lines, with the highest accumulation in the three-gene overexpression line and comparatively lower levels in the antisense lines (**Figure 6D**) (Loussauarn et al. 2017). Additional oxidised derivatives, including rosmanol, 11,12-di-*O*-methylisorosmanol, and rosmaridiphenol, were detected only in the three-gene overexpression and corresponding antisense lines (**Figure 6D**). Rosmaridiphenol and galdosol were specifically present in the three-gene and *SoCYP76AK6* lines, respectively, while rosmadial was detected exclusively in the *SoCYP76AK6* antisense line (**Figures 4D and 6D**) (Nakatani et al. 1983; Gericke et al. 2018).

Among all the wet lab experimental findings of the present study, the three-gene overexpression line *SoKSL:SoHFS:SoCYP76AK6* showed the highest abundance of ferruginol, carnosic acid, and carnosol derivatives. These data suggest that co-expression of the genes led to the formation of a metabolon, resulting in simultaneous high production of *Salvia*-related diterpenes. Further, CO and CA accumulated at high levels in the *SoKSL* line was found to be comparable with other transient lines; thereby, they act as a strong checkpoint in the substantial accumulation of significant diterpenes in *S. officinalis* (**Figure 1**; **Figure 6**) (Jia et al. 2022).

### 4.5. Homologous vs Heterologous expression of CO biosynthetic cascade

In the present study, experiments related to overexpression of the CO biosynthetic pathway in both the homologous (*S. officinalis*) and heterologous (*N. benthamiana*) systems yielded promising results. The substantially higher CA levels that were observed in *N. benthamiana* as compared to *S. officinalis* support the relevance and utility of *N. benthamiana* as a model platform for the production of specialised diterpenes **(Figure 7; Supplementary Table S4**). Although previous studies have indicated that the conversion of CA to CO can occur non-enzymatically, the precise biosynthetic link between these two compounds remains by and large incompletely elucidated (Scheler et al. 2016; Lanier et al. 2023). In native *S. officinalis* leaves, co-expression of the four pathway genes led to preferential accumulation of CA (399 μg/100 mg leaf tissue) and CO (80 μg/100 mg). In contrast, transient co-expression of the same genes in *N. benthamiana* produced substantially higher CA (1550 μg/100 mg) but only trace amount of CO (3 μg/100 mg) (**Figure 7; Supplementary Table S4**). These results put together suggest that CA accumulates readily in *N. benthamiana* though only minimally gets converted to CO, most likely due to the absence of one or more CYP enzymes or other accessory factors which are present in *S. officinalis* and are critically required for the oxidative steps and intramolecular lactonization in the heterologous host.

Notably, CO accumulation increased in the native system (*S. officinalis*) after overexpression of the CA biosynthetic pathway, whereas markedly lower levels were detected in the heterologous system *(N. benthamiana*) (**Figure 7; Supplementary Table S4**). The relatively low yield of CA and CO in *Nicotiana benthamiana* may be due to tissue specificity, the cellular milieu, and an incomplete reconstituted CO pathway.

In native *Salvia* and *Rosmarinus* species, CA is known to accumulate preferentially in glandular trichomes, whereas CO is relatively more abundant in leaf tissues after the removal of trichome. (Božić et al. 2015; Brückner et al. 2014; Birtić et al. 2015). *N. benthamiana* lacks the specialized glandular trichomes of the Lamiaceae, and its leaf mesophyll tissues therefore does not fully reciprocate the native cellular microenvironment that support efficient interconversion of CA to CO.

The conversion of CA to CO proceeds via oxidation followed by intramolecular lactonization. This process can occur spontaneously under favourable conditions of oxygen availability, pH, presence of catalyst or oxidative stress, as demonstrated both chemically and in heterologous systems. The glandular trichomes or specific leaf compartments of *Salvia* and *Rosmarinus* are likely to provide a suitable pH, redox potential, and local oxygen environment that promote this conversion. In contrast, the cytosolic or plastidial compartments in which the pathway enzymes are expressed in *N. benthamiana* may not optimally support the spontaneous oxidation and subsequent lactonization of CA, resulting in lower CO accumulation relative to CA.

Moreover, it can be ascertained that *in vitro* activity alone does not rule out the involvement of additional enzymes in the consecutive oxidation of abietane-type diterpenes. A relevant parallel instance is found in the artemisinin pathway of *Artemisia annua*, where CYP71AV1 catalyses the successive oxidation of amorpha-4,11-diene at C-12 to artemisinic aldehyde and artemisinic acid; however, alcohol dehydrogenase (ADH1) and artemisinic aldehyde dehydrogenase (ALDH1) are also required for the final oxidation steps within glandular trichome cells. This finding suggests that additional enzymes acting downstream of CYP76AK6 contribute to abietane-type diterpene biosynthesis in *Salvia* and *Rosmarinus*. Intramolecular lactonization is known to be frequently catalysed by members of the CYP71D subfamily, and enzymes of this family may participate in CO formation (Frey et al. 2018; Hu et al. 2023). If such an enzyme exists in the native hosts but is absent from *N. benthamiana*, its absence would limit CO production even when CA is formed. Finally, *N. benthamiana* also possesses an active endogenous metabolism (including oxidases and glycosyltransferases) that can divert pathway intermediates or CA itself into alternative products.

Thus, the homologous system, namely, *S. officinalis* is inferred to be better for CO production than the heterologous systems such as *N. benthamiana* and the *S. cerevisiae* yeast system. Among all findings, CO levels were highest in *S. officinalis* leaves overexpressing *SoKSL*. It was found to be higher than the cumulative production of CA and CO in the yeast platforms (Wei et al. 2022; Carsanba et al. 2025).

## 5. Conclusion and future directions

The functional roles of the three genes, namely, *SoKSL*, *SoHFS*, and *SoCYP76AK6* in the CA and CO biosynthetic pathway were characterized in the native system - *Salvia officinalis*. The identified genetic cascades from *S. officinalis* were then sequentially reconstructed in *Nicotiana benthamiana*. Findings from the homologous system indicate that *S. officinalis* represents the most suitable native platform for CA and CO biosynthesis. Reconstruction of the CA and CO pathway in the model system, such as, *N. benthamiana* provided novel insights into this pathway. Future research directions focusing on the native system might include: (a) generating stable transgenic lines in *S. officinalis* using the identified genetic cascades to enhance CA and CO biosynthesis; (b) mining of candidate genes within the CYP71D family through co-expression analysis; (c) trichome-targeted pathway engineering using trichome-specific promoters; (d) targeting CA and CO pathway genes using CRISPRa technology and the production of marker-free lines.

## Author contributions

GT performed all the experiments and wrote the manuscript. RB assisted RS in conceptualization, performed data analysis and revised the manuscript. RS conceived the idea, secured the funding and supervised GT and RB. RD assisted in LC-HRMS analysis.

## Acknowledgements

GT acknowledge the Department of Biotechnology, Government of India, for the financial support through the JRF Programme **(Fellow no: DBT/2021-22/BU/1807).** RS acknowledge the Department of Biotechnology, Government of India, for financial support through the “**DBT-Emerging Frontiers in Biotechnology**” grant no.**BT/PR54483/BSA/33/332/2024.** We would like to acknowledge **EUROFINS, Genomics**, Bengaluru, for the transcriptomics analysis and the **DBT-BUILDER (BT/INF/22/SP43045/2021)** programme, JSS University, and **CSIR-NIIST**, Thiruvananthapuram, for the LC-HRMS analysis.

## Data availability

The raw files of the *S. officinalis* leaf transcriptome data were submitted to NCBI under **BioProject ID PRJNA1296840.**

## Supplementary Figures

**Supplementary Figure S1:** Phylogenetic tree of *So*KSL, *So*HFS and *So*CYP76AK6 with orthologous candidates belonging to the *Salvia* genus and other species. The tree was constructed using the Neighbor-Joining method in MEGA 12 with 1,000 bootstrap replications. Bootstrap values are shown at the nodes, and the scale bar represents 0.10 substitutions per site.

**Supplementary Figure S2:** Multiple sequence alignment of *So*HFS with ferruginol synthases of *Salvia fruticosa* (A0A0C5QRZ2) and *Salvia miltiorrhiza* (S4UX02.1). Conserved regions corresponding to characteristic CYP domains—such as the heme-binding motif and PERF region are highlighted. The amino acids (E301, E303, F478) corresponding to the 11-hydroxy ferruginol synthase activity were highlighted (Scheler et al. 2016).

**Supplementary Figure S3**: **A**. *In silico* analysis of *So*KSL; **B**. *In silico* analysis of *So*HFS; **C**. *In silico* analysis of *So*CYP76AK6 in DeepLoc 2.0.

**Supplementary Figure S4**: **A**. Confocal image of the control – pUC19:mCherry. **B**. Confocal image of the control-pBYR-GFP.

**Supplementary Figure S5**: **A**. Vector map showing pBI121:*KSL*, pBI121:*KSLAS* **B**. pRI101-AN:*HFS,* pRI101-AN:*HFSAS*. **C**. pBI121:*CYP76AK6*, pBI121:*CYP76AK6AS*.

**Supplementary Figure S6**: HPLC chromatograms of carnosol and carnosic acid standards and extracts of *Salvia officinalis* leaves infiltrated with pBI121:*SoKSL*, pBI121:*SoKSLAS,* pRI101-AN:*SoHFS*, pRI101-AN:*SoHFS AS,* pBI121:*SoCYP76AK6*, pBI121:*SoCYP76AK6AS,* pBI121:EV either alone or in combinations.

**Supplementary Figure S7**: LC-HRMS chromatograms of significant terpenes from extracts of *Salvia officinalis* leaves.

**Supplementary Figure S8:** Comparative HPLC chromatograms of CO and CA biosynthetic pathway gene overexpression in homologous (*S. officinalis*) and heterologous systems *(N. benthamiana*).

## Supplementary Tables

**Supplementary Table S1:** Percent amino acid sequence identity of the *So*KSL, when compared to orthologous candidates across *Salvia* genus.

**Supplementary Table S2:** Percent amino acid sequence identity of the *So*HFS, when compared to orthologous candidates across *Salvia* genus.

**Supplementary Table S3:** Percent amino acid sequence identity of the *So*CYP76AK6, when compared to orthologous candidates across *Salvia* genus.

**Supplementary Table S4:** HPLC quantification yield of CO and CA detected in *Salvia officinalis* tissues infiltrated with pBI121:*SoKSL*, pBI121:*SoKSL AS,* pRI101-AN:*SoHFS*, pRI101-AN: *SoHFSAS,* pBI121:*SoCYP76AK6,* pBI121:*SoCYP76AK6AS* pBI121:EV either in alone or co-infiltration.

**Supplementary Table S5:** LC-HRMS analysis of various diterpenoids detected in *Salvia officinalis* tissues infiltrated with pBI121:*SoKSL*, pBI121:*SoKSL AS,* pRI101-AN:*SoHFS*, pRI101-AN: *SoHFSAS,* pBI121:*SoCYP76AK6,* pBI121:*SoCYP76AK6AS* pBI121:EV, either alone or in co-infiltration

**Supplementary Table S6**: RT-PCR primers and cloning primers employed in the present study

**Supplementary File S1:** Nucleotide and Protein sequences of SoCPS, SoKSL, SoHFS and SoCYP76AK6.

---

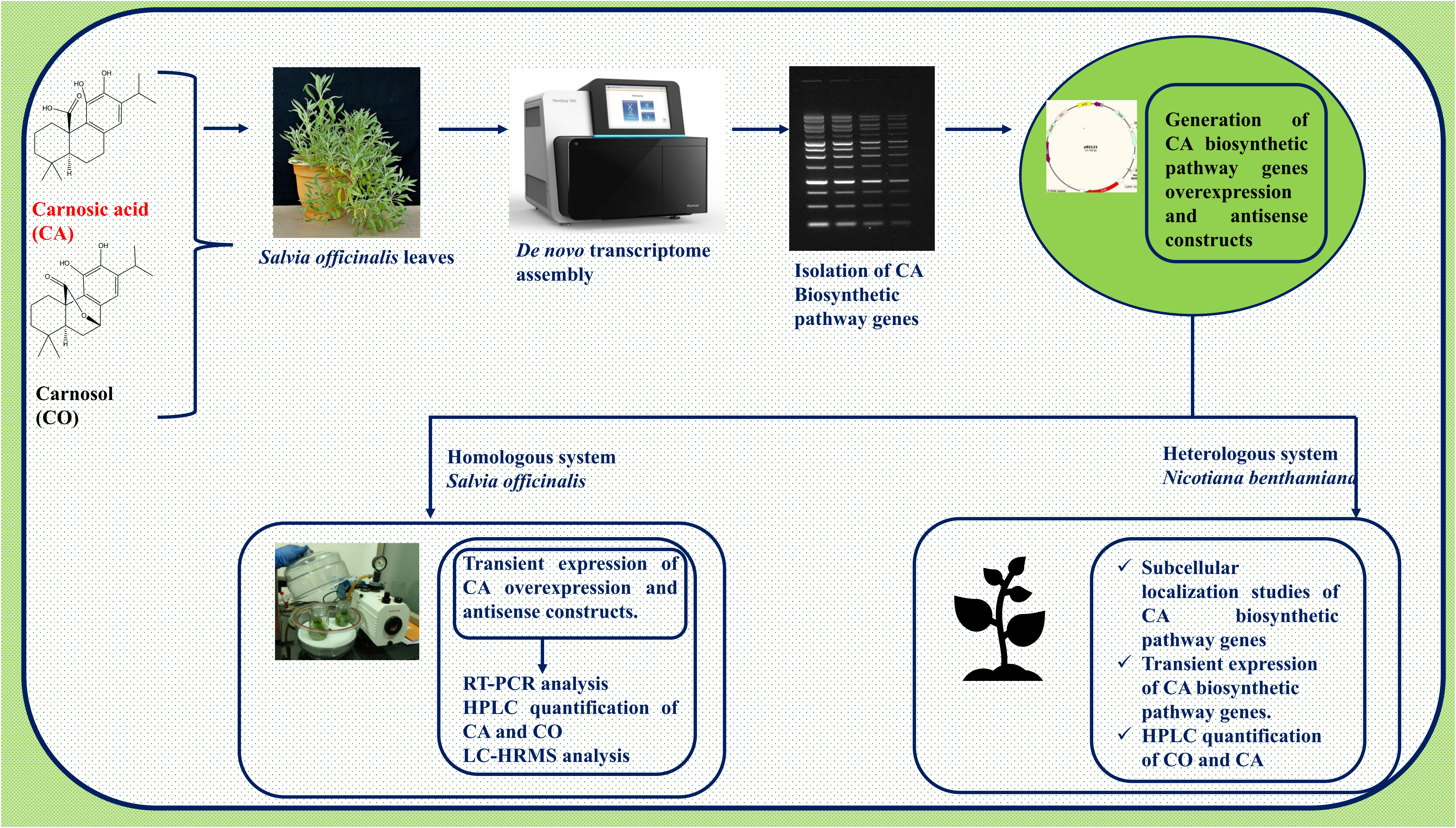

## References

Akacha, B.B., Kačániová, M., Mekinić, I.G., Kukula-Koch, W., Koch, W., Orhan, I.E., Čmiková, N., Taglieri, I., Venturi, F., Samartin, C. and Bouteraa, M.T., 2024. Sage (Salvia officinalis L.): A botanical marvel with versatile pharmacological properties and sustainable applications in functional foods. South African journal of botany, 169, pp.361–382. DOI: 10.1016/j.sajb.2024.04.044.

Bathe, U. and Tissier, A., 2019. Cytochrome P450 enzymes: A driving force of plant diterpene diversity. Phytochemistry, 161, pp.149–162. DOI: 10.1016/j.phytochem.2018.12.003.

Birtić, S., Dussort, P., Pierre, F.X., Bily, A.C. and Roller, M., 2015. Carnosic acid. Phytochemistry, 115, pp.9–19.. DOI: 10.1016/j.phytochem.2014.12.026.

Božić, D., Papaefthimiou, D., Brückner, K., De Vos, R.C., Tsoleridis, C.A., Katsarou, D., Papanikolaou, A., Pateraki, I., Chatzopoulou, F.M., Dimitriadou, E. and Kostas, S., 2015. Towards elucidating carnosic acid biosynthesis in Lamiaceae: functional characterization of the three first steps of the pathway in Salvia fruticosa and Rosmarinus officinalis. PloS one, 10(5), p.e0124106.DOI 10.1371/journal.pone.0124106.

Brückner, K., Božić, D., Manzano, D., Papaefthimiou, D., Pateraki, I., Scheler, U., Ferrer, A., de Vos, R.C., Kanellis, A.K. and Tissier, A., 2014. Characterization of two genes for the biosynthesis of abietane-type diterpenes in rosemary (Rosmarinus officinalis) glandular trichomes. Phytochemistry, 101, pp.52–64. 10.1016/j.phytochem.2014.01.021

Carsanba, E., Fernandes, S., Beato, F., Carvalho, L.C., Pintado, A., Lopes, A., Ribeiro, M., Leal, T., Pintado, M. and Oliveira, C., 2025. Carnosic Acid Production from Sugarcane Syrup by Engineered Yeast in Fed-Batch Fermentation. Fermentation, 11(3), p.147. DOI: 10.3390/fermentation11030147

Chen, X., Wei, C., Zhao, J., Zhou, D., Wang, Y., Zhang, S., Zuo, H., Dong, J., Zhao, Z., Hao, M. and He, X., 2024. Carnosic acid: an effective phenolic diterpenoid for prevention and management of cancers via targeting multiple signaling pathways. Pharmacological Research, 206, p.107288.10.1016/j.phrs.2024.107288.

Christianson, D.W., 2017. Structural and chemical biology of terpenoid cyclases. Chemical reviews, 117(17), p.11570.DOI: 10.1021/acs.chemrev.7b00287.

Ecker, J.R. and Davis, R.W., 1986. Inhibition of gene expression in plant cells by expression of antisense RNA. Proceedings of the National Academy of Sciences, 83(15), pp.5372–5376.DOI: 10.1073/pnas.83.15.5372

Exarchou, V., Kanetis, L., Charalambous, Z., Apers, S., Pieters, L., Gekas, V. and Goulas, V., 2015. HPLC-SPE-NMR characterization of major metabolites in Salvia fruticosa Mill. extract with antifungal potential: Relevance of carnosic acid, carnosol, and hispidulin. Journal of agricultural and food chemistry, 63(2), pp.457–463.DOI: 10.1021/jf5050734

Fagoaga, C., Tadeo, F.R., Iglesias, D.J., Huerta, L., Lliso, I., Vidal, A.M., Talon, M., Navarro, L., García-Martínez, J.L. and Pena, L., 2007. Engineering of gibberellin levels in citrus by sense and antisense overexpression of a GA 20-oxidase gene modifies plant architecture. Journal of experimental botany, 58(6), pp.1407–1420.DOI: 10.1093/jxb/erm004.

Farhadi, F., Baradaran Rahimi, V., Mohamadi, N. and Askari, V.R., 2023. Effects of rosmarinic acid, carnosic acid, rosmanol, carnosol, and ursolic acid on the pathogenesis of respiratory diseases. Biofactors, 49(3), pp.478–501. DOI: 10.1002/biof.1929.

Frey, Maximilian, Katharina Schmauder, Irini Pateraki, and Otmar Spring. "Biosynthesis of Eupatolide—A metabolic route for sesquiterpene lactone formation involving the P450 enzyme CYP71DD6." ACS Chemical Biology 13, no. 6 (2018): 1536–1543. DOI: 10.1021/acschembio.8b00126

Gericke, S., Lübken, T., Wolf, D., Kaiser, M., Hannig, C. and Speer, K., 2018. Identification of new compounds from sage flowers (Salvia officinalis L.) as markers for quality control and the influence of the manufacturing technology on the chemical composition and antibacterial activity of sage flower extracts. Journal of Agricultural and Food Chemistry, 66(8), pp.1843–1853. DOI: 10.1021/acs.jafc.8b00581

Ghorbani, A. and Esmaeilizadeh, M., 2017. Pharmacological properties of Salvia officinalis and its components. Journal of traditional and complementary medicine, 7(4), pp.433–440.DOI: 10.1016/j.jtcme.2016.12.014.

Guo, J., Ma, X., Cai, Y., Ma, Y., Zhan, Z., Zhou, Y.J., Liu, W., Guan, M., Yang, J., Cui, G. and Kang, L., 2016. Cytochrome P450 promiscuity leads to a bifurcating biosynthetic pathway for tanshinones. New Phytologist, 210(2), pp.525–534. DOI: 10.1111/nph.13790.

Gutensohn, M., Hartzell, E. and Dudareva, N., 2022. Another level of complex-ity: The role of metabolic channeling and metabolons in plant terpenoid metabolism. Frontiers in Plant Science, 13, p.954083. DOI: 10.3389/fpls.2022.954083.

Hall, C.A., Cuppett, S.L. and Dussault, P., 1998. Synthesis and antioxidant activity of rosmariquinone and several analogues. Journal of agricultural and food chemistry, 46(4), pp.1303–1310. DOI: 10.1021/jf970742k.

Han, D., Li, W., Hou, Z., Lin, C., Xie, Y., Zhou, X., Gao, Y., Huang, J., Lai, J., Wang, L. and Zhang, L., 2023. The chromosome-scale assembly of the Salvia rosmarinus genome provides insight into carnosic acid biosynthesis. The Plant Journal, 113(4), pp.819–832. DOI: 10.1111/tpj.16087.

Hu, J., Qiu, S., Wang, F., Li, Q., Xiang, C.L., Di, P., Wu, Z., Jiang, R., Li, J., Zeng, Z. and Wang, J., 2023. Functional divergence of CYP76AKs shapes the chemodiversity of abietane-type diterpenoids in genus Salvia. Nature Communications, 14(1), p.4696. DOI: 10.1038/s41467-023-40401-y

Ignea, C., Athanasakoglou, A., Ioannou, E., Georgantea, P., Trikka, F.A., Loupassaki, S., Roussis, V., Makris, A.M. and Kampranis, S.C., 2016. Carnosic acid biosynthesis elucidated by a synthetic biology platform. Proceedings of the National Academy of Sciences, 113(13), pp.3681–3686.DOI: 10.1073/pnas.1523787113.

Jia, Q., Brown, R., Köllner, T.G., Fu, J., Chen, X., Wong, G.K.S., Gershenzon, J., Peters, R.J. and Chen, F., 2022. Origin and early evolution of the plant terpene synthase family. Proceedings of the National Academy of Sciences, 119(15), p.e2100361119. DOI: 10.1073/pnas.2100361119.

Lanier, E.R., Andersen, T.B. and Hamberger, B., 2023. Plant terpene specialized metabolism: complex networks or simple linear pathways?. The Plant Journal, 114(5), pp.1178–1201. DOI: 10.1111/tpj.16177

Li, C.Y., Yang, L., Liu, Y., Xu, Z.G., Gao, J., Huang, Y.B., Xu, J.J., Fan, H., Kong, Y., Wei, Y.K. and Hu, W.L., 2022. The sage genome provides insight into the evolutionary dynamics of diterpene biosynthesis gene cluster in plants. Cell reports, 40(7). DOI: 10.1016/j.celrep.2022.111236.

Li, J., Mutanda, I., Wang, K., Yang, L., Wang, J. and Wang, Y., 2019. Chloroplastic metabolic engineering coupled with isoprenoid pool enhancement for committed taxanes biosynthesis in Nicotiana benthamiana. Nature Communications, 10(1), p.4850.DOI: 10.1038/s41467-019-12879-y

Li, R.E.N., Linglong, L.U.O., Zhimin, H.U., Ying, M.A., Jian, W.A.N.G., Baolong, J.I.N., Tong, C.H.E.N., Jinfu, T.A.N.G., Guanghong, C.U.I. and Juan, G.U.O., 2023. Functional characterization of CYP81C16 involved in the tanshinone biosynthetic pathway in Salvia miltiorrhiza. Chinese Journal of Natural Medicines, 21(12), pp.938–949. DOI: 10.1016/S1875-5364(23)60484-4.

Loussouarn, M., Krieger-Liszkay, A., Svilar, L., Bily, A., Birtić, S. and Havaux, M., 2017. Carnosic acid and carnosol, two major antioxidants of rosemary, act through different mechanisms. Plant physiology, 175(3), pp.1381–1394. DOI: 10.1104/pp.17.01183.

Mafu, S. and Zerbe, P., 2018. Plant diterpenoid metabolism for manufacturing the biopharmaceuticals of tomorrow: prospects and challenges. Phytochemistry Reviews, 17(1), pp.113–130.DOI: 10.1007/s11101-017-9513-5.

Munné-Bosch, S. and Alegre, L., 2001. Subcellular compartmentation of the diterpene carnosic acid and its derivatives in the leaves of rosemary. Plant physiology, 125(2), pp.1094–1102.DOI: 10.1104/pp.125.2.1094.

Nakatani, N. and Inatani, R., 1983. A new diterpene lactone, rosmadial, from rosemary (Rosmarinus officinalis L.). Agricultural and Biological Chemistry, 47(2), pp.353–358. DOI: 10.1080/00021369.1983.10865620.

Pauwels, L., Morreel, K., De Witte, E., Lammertyn, F., Van Montagu, M., Boerjan, W., Inzé, D. and Goossens, A., 2008. Mapping methyl jasmonate-mediated transcriptional reprogramming of metabolism and cell cycle progression in cultured Arabidopsis cells. Proceedings of the National Academy of Sciences, 105(4), pp.1380–1385.DOI: 10.1111/j.1399-3054.2009.01257.x

Pichersky, E. and Raguso, R.A., 2018. Why do plants produce so many terpenoid compounds?. New Phytologist, 220(3), pp.692–702. DOI: 10.1111/nph.14178.

Revuru, B., Thashanamoorthi, G., Demiwal, P., Sircar, D. and Ramalingam, S., 2025. SmERF6 promotes the expression of terpenoid pathway in Salvia officinalis and improves the production of high-value abietane diterpenes, carnosol and carnosic acid. Plant and Cell Physiology, 66(3), pp.411–425. DOI: 10.1093/pcp/pcaf007.

Scheler, U., Brandt, W., Porzel, A., Rothe, K., Manzano, D., Božić, D., Papaefthimiou, D., Balcke, G.U., Henning, A., Lohse, S. and Marillonnet, S., 2016. Elucidation of the biosynthesis of carnosic acid and its reconstitution in yeast. Nature communications, 7(1), p.12942. DOI: 10.1038/ncomms12942.

Sharma, Y., Velamuri, R., Fagan, J., Schaefer, J., Streicher, C. and Stimson, J., 2020. Identification and characterization of polyphenols and volatile terpenoid compounds in different extracts of garden sage (Salvia officinalis L.). Pharmacognosy Research, 12(2), pp.149–149.DOI: 10.4103/pr.pr_92_19

Thashanamoorthi, G., Revuru, B. and Ramalingam, S., 2026. Terpene Synthases and Cytochrome P450s: Partners in Plant Diterpene Diversity. Critical Reviews in Plant Sciences, 45(4), pp.275–298. DOI: 10.1080/07352689.2026.2718858

Wang, J., Zhao, Y., Zhang, Y., Su, P., Hu, T., Lu, Y., Zhang, R., Zhou, J., Ma, B., Gao, W. and Huang, L., 2018. Overexpression and RNAi-mediated downregulation of TwIDI regulates triptolide and celastrol accumulation in Tripterygium wilfordii. Gene, 679, pp.195–201.DOI: 10.1016/j.gene.2018.08.072

Wang, Z., Nelson, D.R., Zhang, J., Wan, X. and Peters, R.J., 2023. Plant (di) terpenoid evolution: from pigments to hormones and beyond. Natural product reports, 40(2), pp.452–469.DOI: 10.1039/d2np00054g

Wei, P., Zhang, C., Bian, X. and Lu, W., 2022. Metabolic engineering of Saccharomyces cerevisiae for heterologous carnosic acid production. Frontiers in Bioengineering and Biotechnology, 10, p.916605. DOI: 10.3389/fbioe.2022.916605

Wei, T., Deng, K., Gao, Y., Chen, L., Song, W., Zhang, Y., Wang, C. and Chen, C., 2020. SmKSL overexpression combined with elicitor treatment enhances tanshinone production from Salvia miltiorrhiza hairy roots. Biochemical Engineering Journal, 158, p.107562. DOI: 10.1016/j.bej.2020.107562

Zhou, F. and Pichersky, E., 2020. More is better: the diversity of terpene metabolism in plants. Current opinion in plant biology, 55, pp.1–10. DOI: 10.1016/j.pbi.2020.01.005

