## Supplemental figures for "Pathway reconstitution in *Salvia officinalis* and *Nicotiana benthamiana* shows host-dependent partitioning of abietane diterpenes"

**Supplementary Figure S1:** Phylogenetic tree of *So*KSL , SoHFS and SoCYP76AK6 with orthologous candidates belonging to the *Salvia* genus and other species. The tree was constructed using the Neighbour-Joining method in MEGA 12 with 1,000 bootstrap replications. Bootstrap values are shown at the nodes and the scale bar represents 0.10 substitutions per site.

*Salvia miltiorrhiza* Ferruginol synthase

*Salvia hispanica* Ferruginol synthase like

*Salvia splendens* Ferruginol synthase 1

*Salvia splendens* Ferruginol synthase CYP2

*Salvia dorisiana* CYP450

*Salvia hispanica* Ferruginol synthase-like

*Salvia miltiorrhiza* Sugiol Synthase

*Salvia miltiorrhiza* CYP76AH3

*Salvia rosmarinus* Ferruginol synthase

*Salvia rosmarinus* CYP76AH22

*Salvia fruticosa* CYP76AH24

***Salvia officinalis So*HFS**

*Salvia pomifera* CYP76AH24

*Salvia miltiorrhiza* CYP76AH1

*Salvia officinalis* CYP76AH57

*Isodon rubescens* CYP76AH30

*Isodon japonicus* Ferruginol synthase

*Ajuga reptans* CYP76AH60

*Callicarpa americana* miltiradiene/abietatriene hydroxylase

*Callicarpa americana* CYP76AH62

*Scutellaria baicalensis* Ferruginol synthase CYP2

*Scutellaria barbata* CYP3

23

24

25

26

27

28

29

30

31

32

33

34

35

36

37

38

39

40

41

42

0.10

*Salvia officinalis* KSL2

***Salvia officinalis So*KS**L

*Salvia fruticosa* KSL1

*Salvia pomifera* miltiradiene synthase

*Salvia rosmarinus* KSL1

*Salvia yangii* Terpene Synthase 3

*Prunella vulgaris* Terpene Synthase 1

*Salvia rosmarinus* KSL1

*Salvia miltiorrhiza* KSL1

*Salvia divinorum* KSL1

*Salvia hispanica* KSL1

*Salvia splendens* KSL1

*Origanum majorana* Terpene Synthase 3

*Leonotis leonurus* Terpene Synthase 4

*Salvia miltiorrhiza* Sclareol Synthase

*Plectranthus barbatus* Diterpene synthase TPS4

*Isodon rubescens* Kaurene synthase 1

*Callicarpa americana* Miltiradiene Synthase

*Leucosceptrum canum* Kaurene Synthase 1

*Leonotis leonurus* terpene synthase 4

99

89

98

72

100

67

100

100

99

93

50

100

44

58

42

77

42

98

0.00

0.07

0.00

0.00

0.00

0.01

0.04

0.05

0.04

0.06

0.12

0.04

0.16

0.29

0.14

0.32

0.13

0.29

0.07

0.04

0.03

0.06

0.06

0.00

0.01

0.00

0.08

0.01

0.08

0.03

0.04

0.03

0.01

0.06

0.01

0.01

0.01

0.01

0.00

0.03

0.10

*Salvia officinalis* Terpene Synthase 1

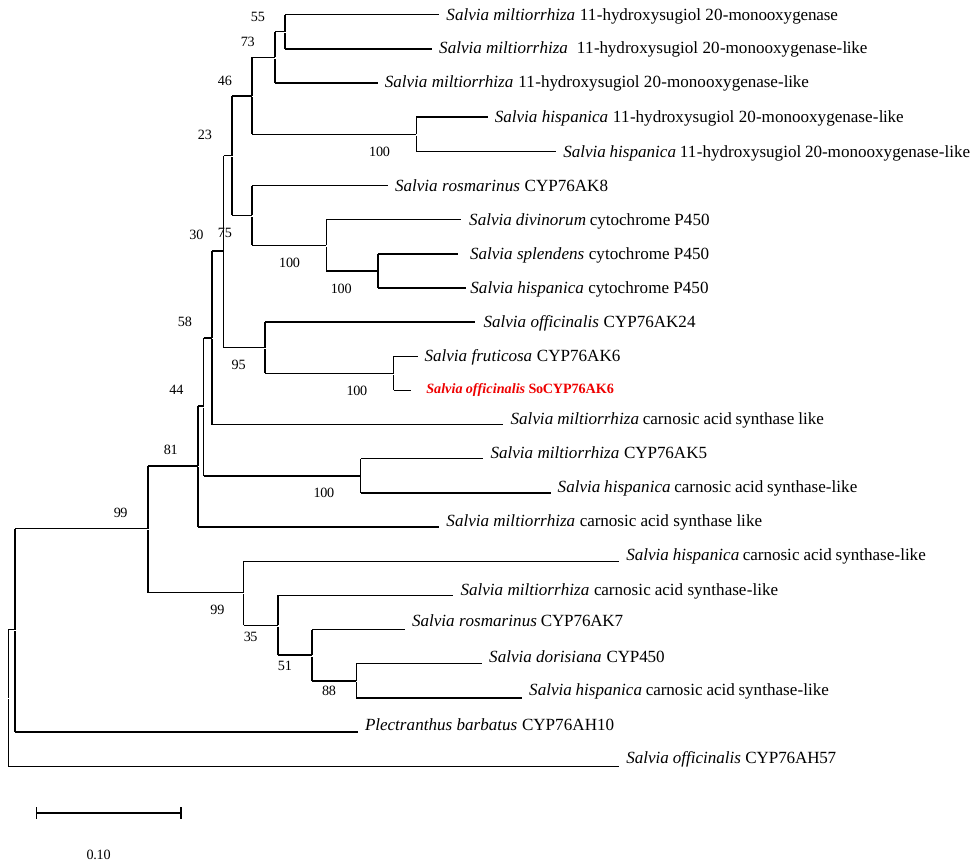

**Supplementary Figure S2:** Multiple sequence alignment of *So*HFS with ferruginol synthases of *Salvia fruticosa* (A0A0C5QRZ2) and *Salvia miltiorrhiza* (S4UX02.1). Conserved regions corresponding to characteristic CYP450 domains—such as the heme-binding motif and PERF region are highlighted. The amino acids (E301, E303, F478) corresponding to the 11-hydroxy ferruginol synthase activity were highlighted (Scheler et al. 2016).

```
Clustal Alignment:

SO-HFS MDPFPLLAAALFIAAT-WFITFKRRRNLPPGPFPYPIVGNMLQLGSQPHETFAKLSKKYG
SF-HFS MDPFPLVAAALFIAAT-WFITFKRRRNLPPGPFPYPIVGNMLQLGSQPHETFAKLSKKYG
SM-FS  MDSFPLLAALFFIAATITFLSFRRRRNLPPGPFPYPIVGNMLQLGANPHQVFAKLSKRYG

       PLMSIHLGSLYTVIVSSPEMAKEIMHKYGQVFSGRTIAQAVHACDHDKISMGFLPVGAEW
       PLMSIHLGSLYTVIISSPEMAKEIMHKYGQVFSGRTIAQAVHACDHDKISMGFLPVGAEW
       PLMSIHLGSLYTVIVSSPEMAKEILHRHGQVFSGRTIAQAVHACDHDKISMGFLPVASEW

       RDMRKICKEQMFSHQSMEDSQNLRKQKLQQLLDYAQKCSEEGRGIDIREAAFITTLNLMS
       RDMRKICKEQMFSHQSMEDSQNLRKQKLQQLLEYAQKCSEEGRGIDIREAAFITTLNLMS
       RDMRKICKEQMFSNQSMEASQGLRRQKLQQLLDHVQKCSDSGRAVDIREAAFITTLNLMS

       ATLFSMQATEFDSKVTMEFKEIIEGVASIVGVPNFADYFPILRPFDPQGVKRRADVYFGR
       ATLFSMQATEFDSKVTMEFKEIIEGVASIVGVPNFADYFPILRPFDPQGVKRRADVYFGR
       ATLFSSQATEFDSKATMEFKEIIEGVATIVGVPNFADYFPILRPFDPQGVKRRADVFFGK

       LLGLIEGYLNERIEFRKANPNAPKKDDFLETLVDALDAKDYKLRTEHLTHLMLDLFVGGS
       LLGLIEGYLNERIEFRKANPNAPKKDDFLETLVDALDAKDYKLKTEHLTHLMLDLFVGGS
       LLAKIEGYLNERLESKRANPNAPKKDDFLEIVVDIIQANEFKLKTHHFTHLMLDLFVGGS

       ETSTTEIEWIMWELVASPEKMAKVKAELKSVMGGEKVVDESMMPRLPYLQAVVKESMRLH
       ETSTTEIEWIMWELLASPEKMAKVKAELKSVMGGEKVVDESMMPRLPYLQAVVKESMRLH
       DTNTTSIEWAMSELVMNPDKMARLKAELKSVAGDEKIVDESAMPKLPYLQAVIKEVMRIH

       PPGPLLLPRKAESDQVVNGYLIPKGAQVLINAWAMGRDSSLWKNPDSFEPERFLDQKIDF
       PPGPLLLPRKAESDQVVNGYLIPKGAQVLINAWAMGRDPSLWKNPDSFEPERFLDQKIDF
       PPGPLLLPRKAESDQEVNGYLIPKGTQILINAYAIGRDPSIWTDPETFDPERFLDNKIDF

       KGTDYELIPFGSGRRVCPGMPLANRILHTVTATLVHNFDWKLERPE-ASDAHKGVLFGFA
       KGTDYELIPFGSGRRVCPGMPLANRILHTVTATLVHNFDWKLERPE-ASDAHKGVLFGFA
       KGQDYELLPFGSGRRVCPGMPLATRILHMATATLVHNFDWKLEDDSTAAADHAGELFGVA

       VRRAVPLKIVPIKA
       VRRAVPLKIVPIKA
       VRRAVPLRIIPI—
```

**Supplementary Figure S3:** DeepLoc 2.0 analysis of CA and CO biosynthetic pathway genes A)SoKSL B)SoHFS C) SoCYP76AK6

A) DeepLoc 2.0- *S. officinalis* - Kaurene Synthase-Like – KSL- **Plastid**

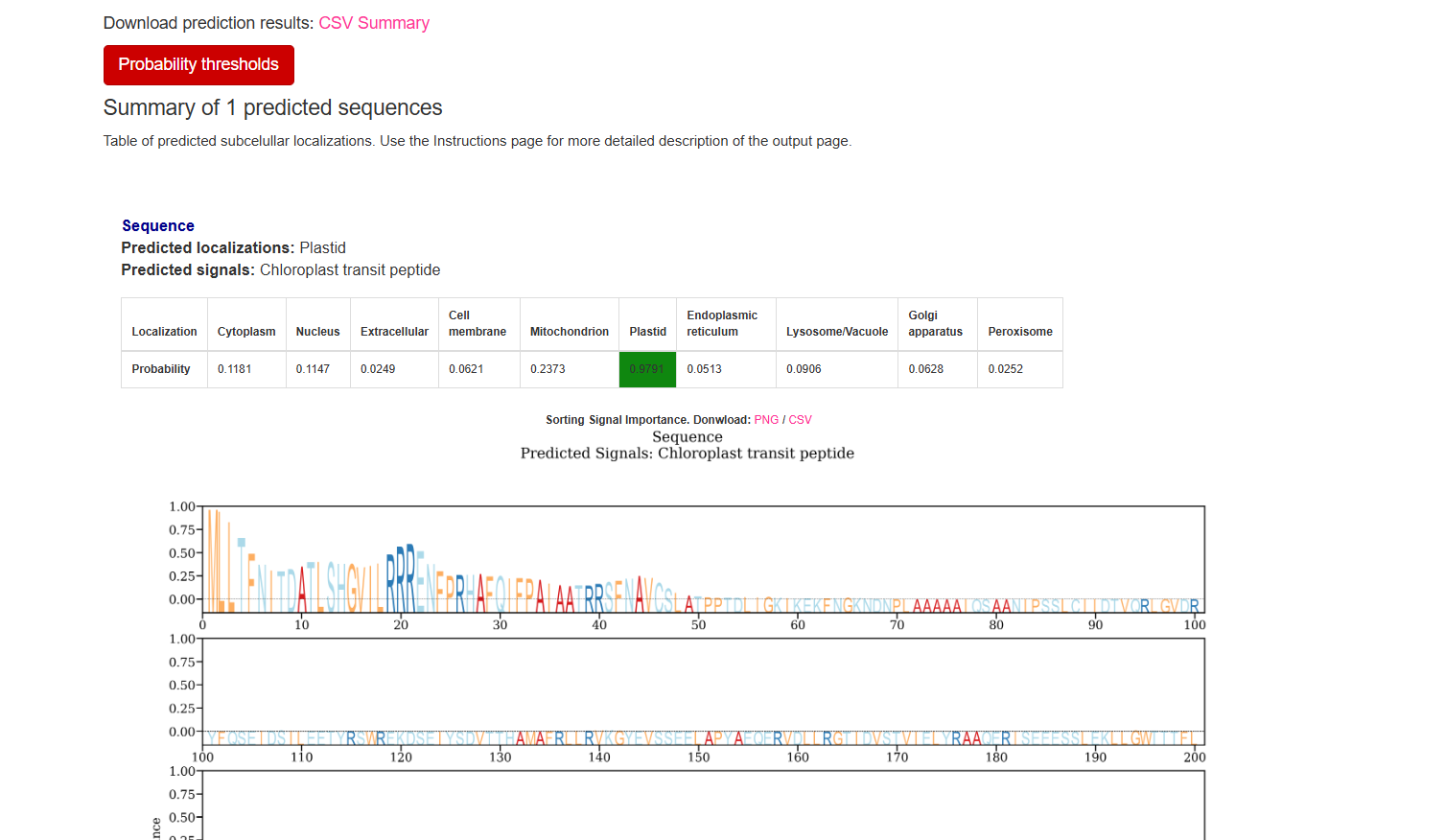

B) DeepLoc 2.0 *S. officinalis-* Hydroxy ferruginol synthase - HFS – **Endoplasmic reticulum**

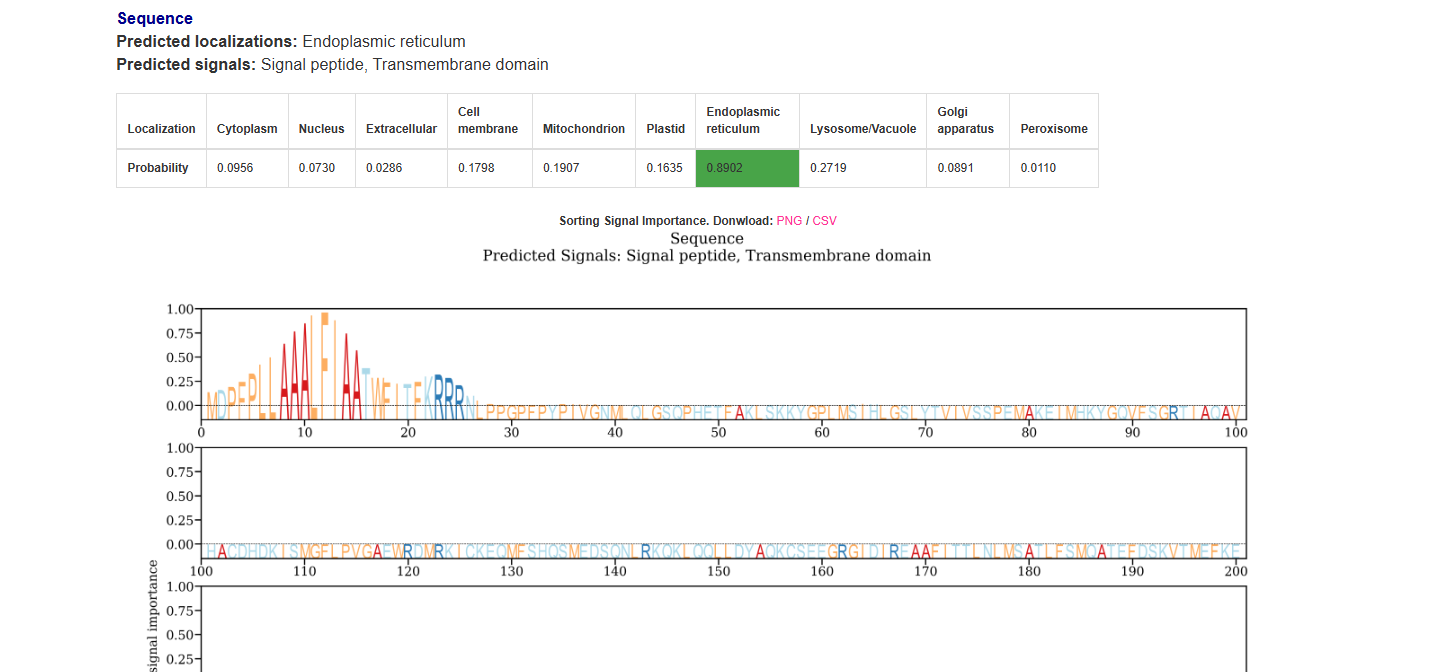

C) DeepLoc 2.0 *S. officinalis-* CYP76AK6- **Endoplasmic reticulum**

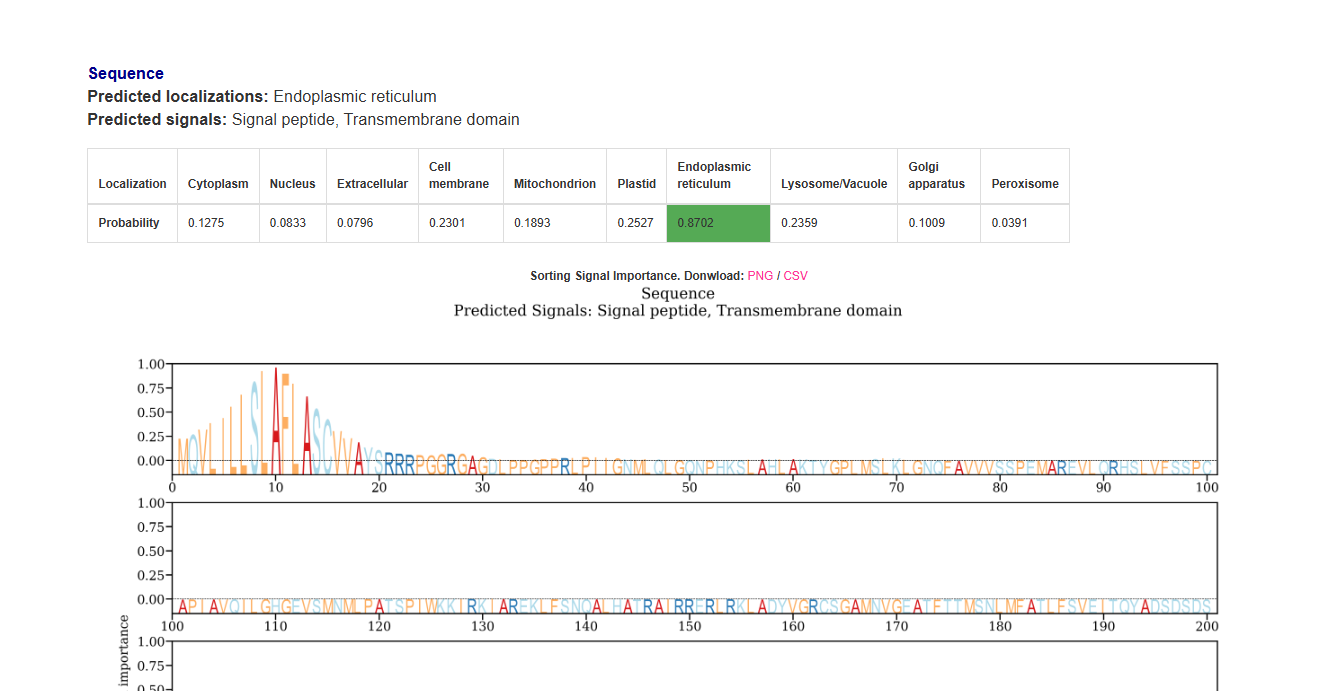

**Supplementary Figure S4:** Confocal analysis of control **S4A: pUC19:mCherry, S4B: pBYR-GFP**

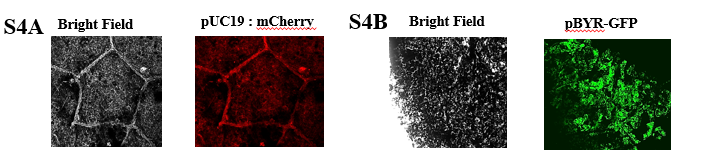

**Supplementary Figure S5**: **3A**. Vector map showing pBI121:*KSL* and pBI121:*KSL* *AS* **3B**. Vector map showing pRI101-AN:*HFS* and pRI101-AN:*HFS* **3C**.Vector map showing pBI121:*CYP76AK6* and pBI121:*CYP76AK6 AS*

**3A**

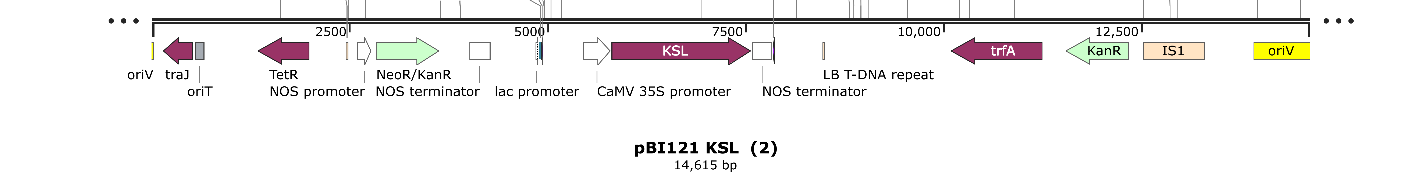

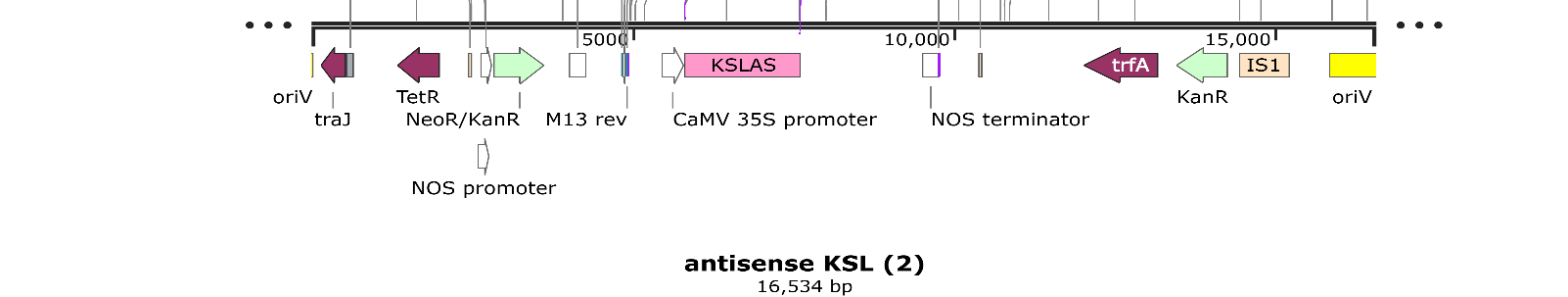

**3B**

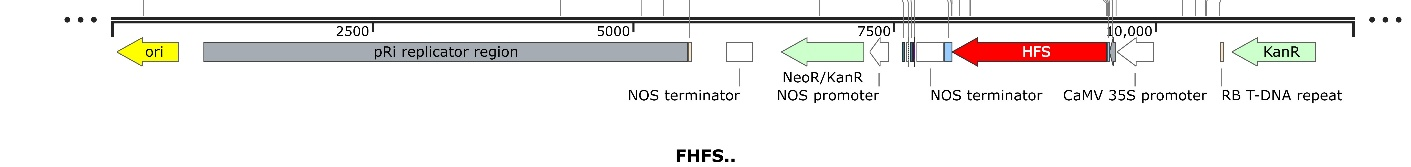

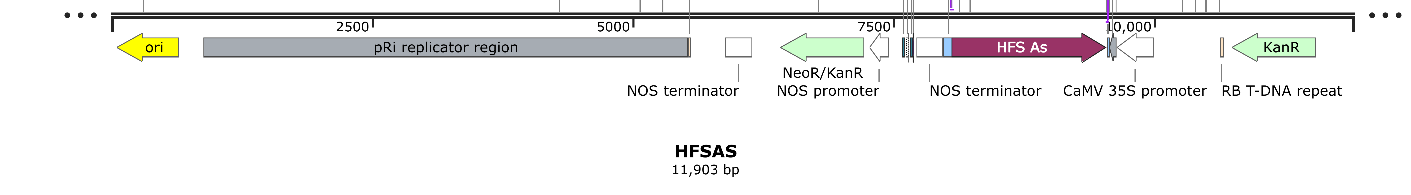

**3C**

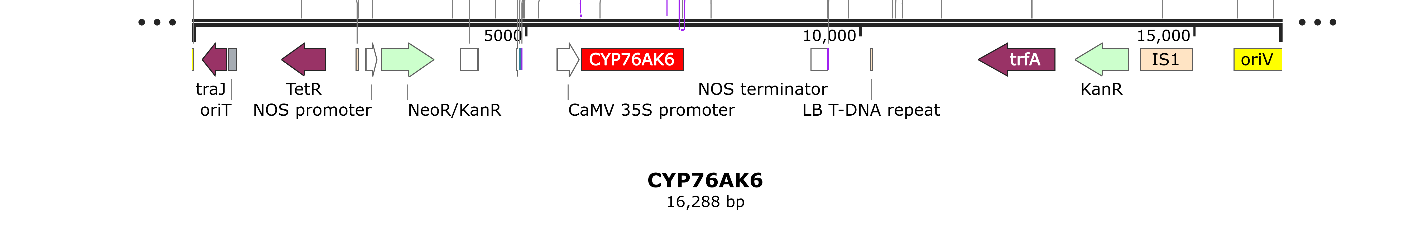

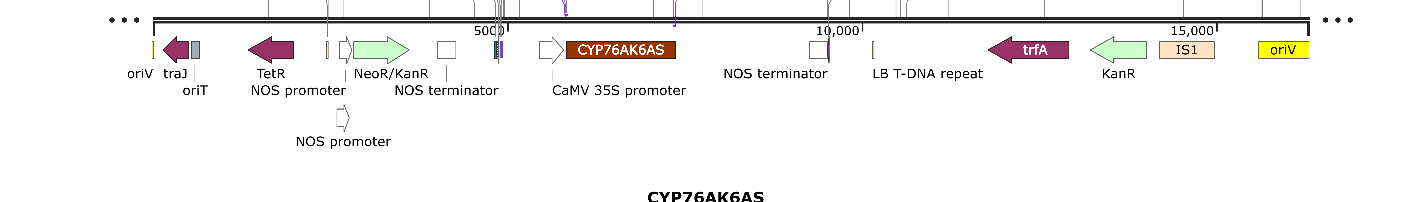

**Supplementary Figure S6**: HPLC chromatograms of carnosol and carnosic acid standards and extracts of *Salvia officinalis* leaves infiltrated with pB1121::*SoKSL*, pBI121::*SoKSLAS,* pRI101-AN::*SoHFS*, pRI101-AN:*:SoHFSAS* and pBI121::EV either alone or in combinations.

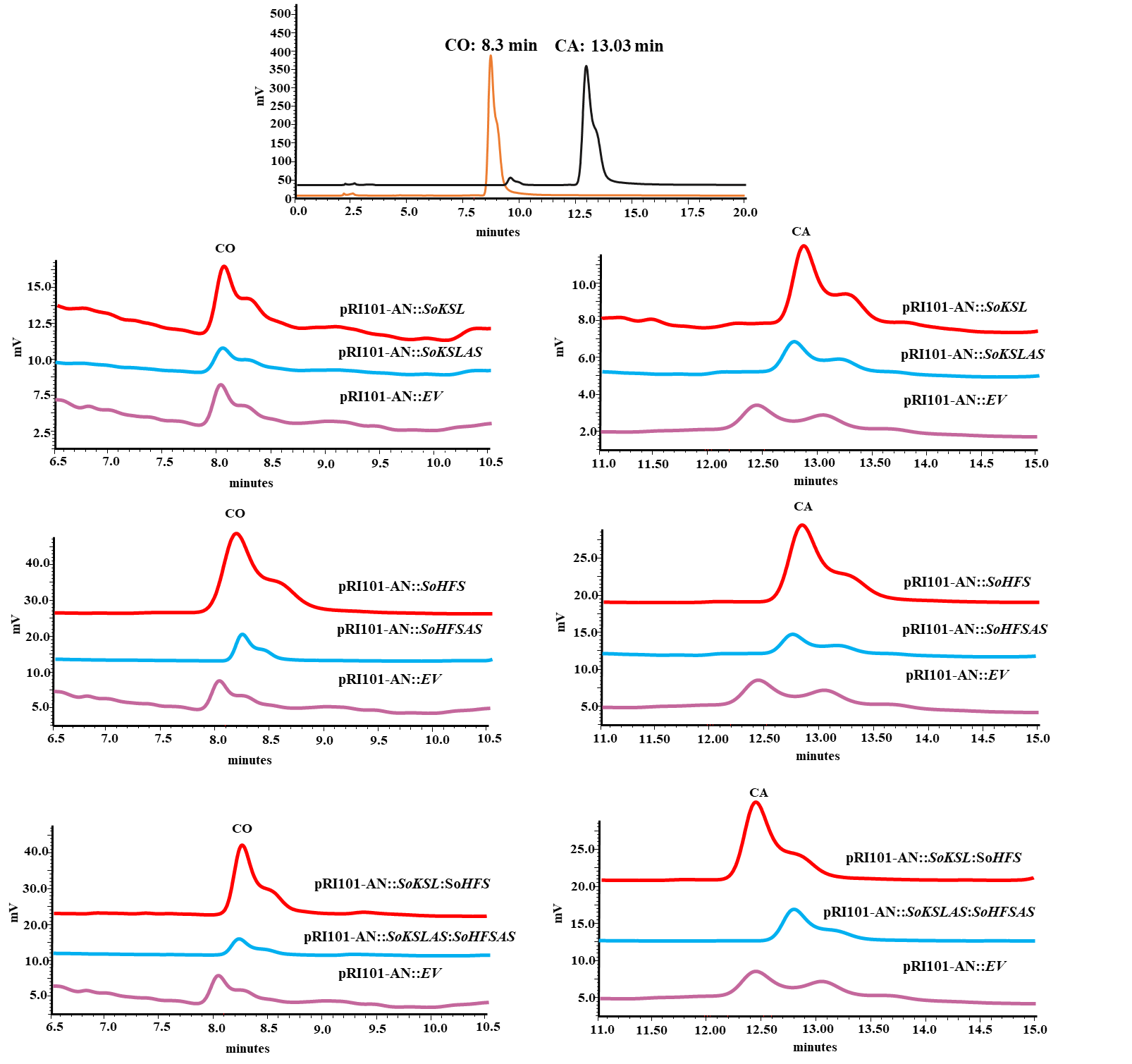

**Supplementary Figure S7**: LC-HRMS mass spectra of diterpenes of extracts of *Salvia officinalis*.

Sugiol

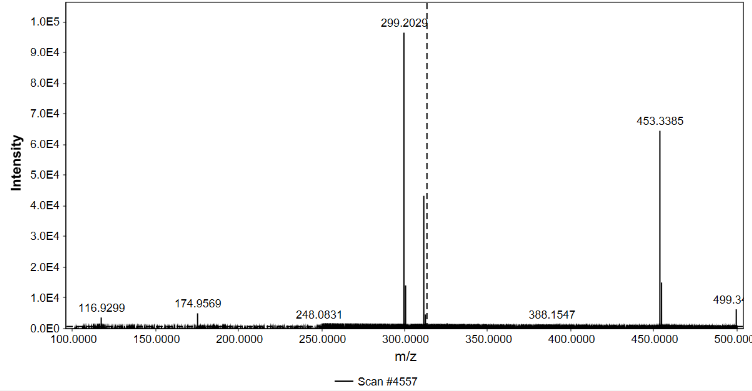

7-O-methyl rosmanol

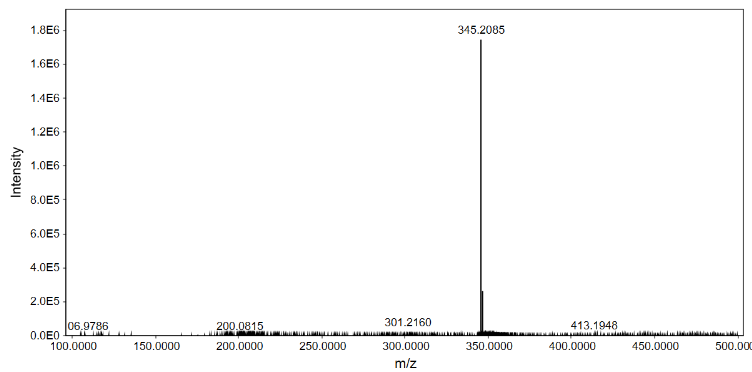

Geranylgeranyl pyrophosphate

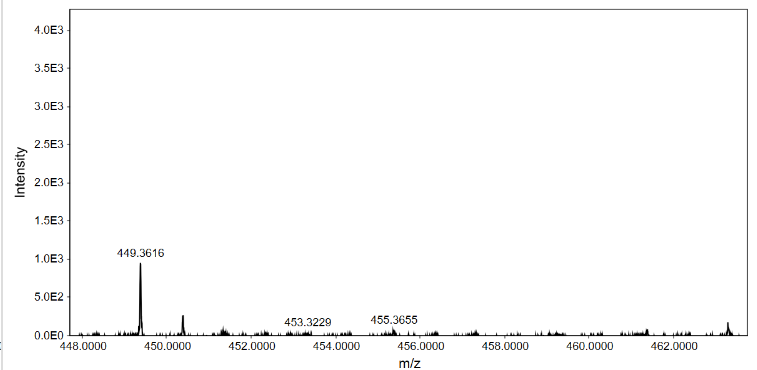

12- methoxy carnosic acid

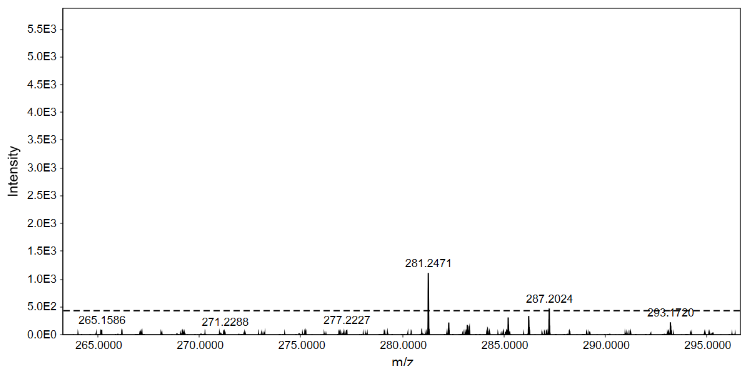

Salviol

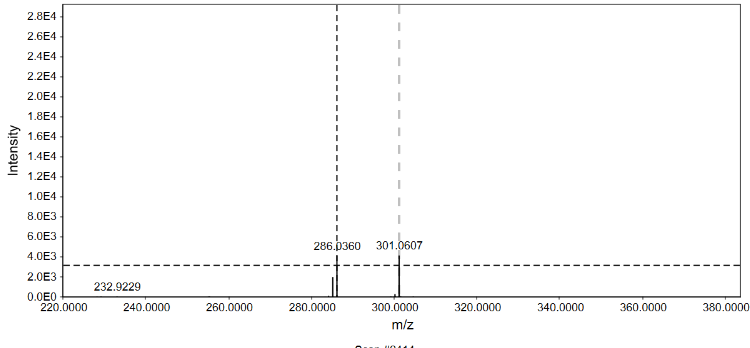

Rosmariquinone

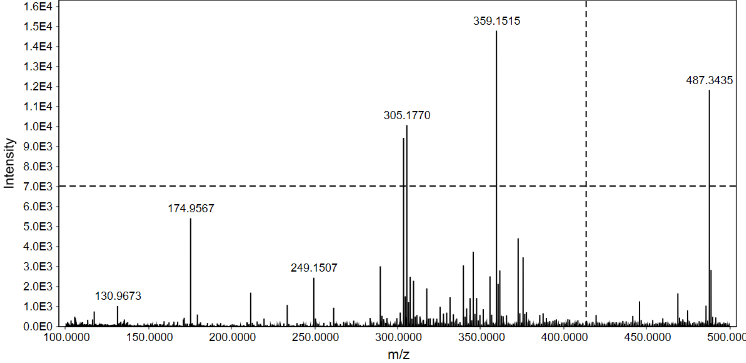

**Supplementary Figure S8**: **Four gene coexpression – Homologous and Heterologous – HPLC analysis**

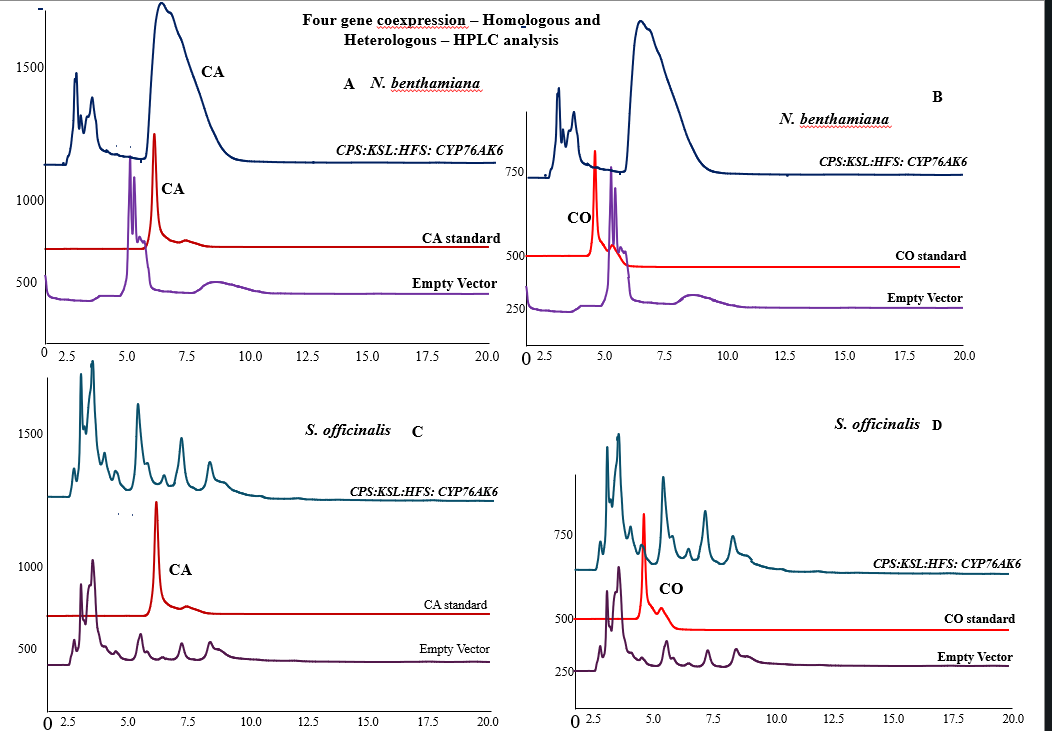
