## Supplemental file for "Pathway reconstitution in *Salvia officinalis* and *Nicotiana benthamiana* shows host-dependent partitioning of abietane diterpenes"

**Supplementary File S1:** Full length nucleotide and protein sequences of *S. officinalis* Copalyl diphosphate synthase (SoCPS), Kaurene synthase like (KSL) and Ferruginol synthase (*So*HFS) and *S. officinalis* CYP76AK6.

*S. officinalis CPS*2 – *Copalyl diphosphate synthase* CDS-2391bp

ATGACCTCTATGTCCTCTCTAAATTTGACACCAGCTATCATCCGCAGGTTGCAGCCCGCGGCAAAGGTTCACCTGCCGGAATTTTACGCCGTATGCGCATGGCTGAACAGCAGCAGCAAACACGCGCCCCTGACTTGCCAAACTCGTCGCAAGCAGCTATCGAAAGTGACGGAATGTCGAGTAGCAAGTCTGGATACGTCACAACTGAGTGAAAAACATACTTCTCCTATTCAAACTCCCGATGAGGTGAATGAAAAGATAGAGGACTATATTGAGTACGTGAAGAATCTTTTGATGACGTCCGGGGACGGGCGAATTAGTGTGTCGCCCTACGACACGTCGATAATCGCCCTAATCAAGGACTTGAAAGGGCGCGACGCCCCGCAGTTTCCGTCGTGTCTCGAGTGGATCGCGCGGAGCCAAAGGGCCGATGGCTCGTGGGGCGATCAATTCTTCTGCATTTACGACCGGATTCTAAATACATTAGCATGTGTCGTTGCCTTGAAATCGTGGAATCTTCACGCTCACATGATCCAAAAAGGCGTGACATACGTCAATGAAAATGTGCACAAACTCAAAGATGGGAATATTGAGCACATGACATCGGGGTTCGAAATCGTGGTTCCCGCCCTTGTTCAAAGAGCCAAAGACTTGGGCATCCAAGGCCTACCTTATGATCATCCCCTCATCAAGGAGATTGCTAACACGAAACAAGGAAGATTAAAAAAGATCCCCAAGGATATGGTATACCAAACACCAACGACTTTACTATTCAGTTTGGAAGGATTGGAAGATTTGGATTGGGAAAAGATTCTGAAACTGCAGTCAGGCGATGGCTCTTTCCTCACTTCTCCGTCGTCCACTGCCCAGGTGTTCATGAAGACCAAAGATGAAAAATGCTTGAAATTCATCGATAACGCCGTCAAGAATTGCGATGGAGGAGCGCCACATACCTATCCAGTCGATGTCTTCGCAAGGCTTTGGGCAGTCGACAGACTACAACGCCTAGGGATTTCCCGTTTCTTTCAGAAGGAAATTAAGTATTTCTTAGACCACATCAACAGCGTTTGGACAGAAAACGGCGTTTTCAGTGGTAGAGATTCCGAATTTTGCGATATCGATGATACCTCTATGGGCATCAGACTACTCAAAATGCATGGATACAACGTCGATCCAAATGCACTTAATCATTTCAAGCAGCCAGATGGGAAATTTTCTTGCTACGGTGGTCAAATGATCGAGTCTGCATCTCCAATATACAATCTCTACAGGGCAGCTCAACTGCGATTTCCAGGAGAAGAAATTCTTGAAGAAGCCACTAAATTTGCCTATAACTTTTTGCAAGAAAAGATAGCCAACAACCAATTTCAAGAAAAATGGGTGATATCCGAGCACTTGATAGATGAGGTTAAGCTCGGGCTGAAGATGCCATGGTACGCCACTCTACCCCGAGTTGAGGCTGCCTATTATCTACAATATTATGCTGCATCTGACGACGTATGGATTGGCAAGGTTTTCTACAGGATGCCAGAAATCAGCAACGACACATACAAAGAGCTCGCGGTATTGGACTTCAACAGATGCCAGGCACAACATCAGTTCGAATGGATTTATATGCAAGAATGGTATCACAGAAGCAGCGTTAGTGAATTTGGGATAAGCAAGAAAGAGCTGCTTCGTGCTTACTTTCTGGCCGCAGCGACCATATTTGAACCTGATAGAACTCAAGAGAGGCTTGTGTGGGCCAAAACCCAAATTGTTTCTAAGATGATCACATCATTTGTTACCAATGGCACTACACTATCTTTGGACCAAAAGACTGCACTTTTATCACAAATTGGACAAAATTTCGATGGCCTCGATGAAATAATTAGTGCAATGAAAGATCACGGACTGGCTGGGACCCTGTTGACAACCTTCCAGCAGCTTCTAGACGGATTCGACAGATACACTCGCCATCAACTGAAAAATGCGTGGAGCCAATGGTTCATGAAATTGCAGCAAGGAGAGGCGAACGGCGGGGAAGACGCAGAGCTCCAAGCAAACATGTTGAACATCTGCGCCGGTCTCATTGCTTTCAATGAAGACGTATTGTCGCACCATGAATACACGGCTCTTTCCACCCTCACTAACAAAATATGCAAGCGCCTCACCCAAATTCAAGATAAAAAGATGCTGGAAGTTGTGGAGGGGAGCATAAAGGATAAGGAACTGGAACAAGATATGCAGGCGTTGGTGAAGTTAGTGCTTGAAGAAAATGGCGGCGGCATGGACAGGAGCATCAAACAGACATTTTTGTCGGTTTTCAAGACTTTTTACTATAGCGCCTACCACGATGATGAGACCACCGATGCTCATATCTTCAAAGTACTCTTTGGACCGGTCGTATGA

CPS2 -*S. officinalis*

MTSMSSLNLTPAIIRRLQPAAKVHLPEFYAVCAWLNSSSKHAPLTCQTRRKQLSKVT

ECRVASLDTSQLSEKHTSPIQTPDEVNEKIEDYIEYVKNLLMTSGDGRISVSPYDTS

IIALIKDLKGRDAPQFPSCLEWIARSQRADGSWGDQFFCIYDRILNTLACVVALKSW

NLHAHMIQKGVTYVNENVHKLKDGNIEHMTSGFEIVVPALVQRAKDLGIQGLPYDHP

LIKEIANTKQGRLKKIPKDMVYQTPTTLLFSLEGLEDLDWEKILKLQSGDGSFLTSP

SSTAQVFMKTKDEKCLKFIDNAVKNCDGGAPHTYPVDVFARLWAVDRLQRLGISRFF

QKEIKYFLDHINSVWTENGVFSGRDSEFCDIDDTSMGIRLLKMHGYNVDPNALNHFK

QPDGKFSCYGGQMIESASPIYNLYRAAQLRFPGEEILEEATKFAYNFLQEKIANNQF

QEKWVISEHLIDEVKLGLKMPWYATLPRVEAAYYLQYYAASDDVWIGKVFYRMPEIS

NDTYKELAVLDFNRCQAQHQFEWIYMQEWYHRSSVSEFGISKKELLRAYFLAAATIF

EPDRTQERLVWAKTQIVSKMITSFVTNGTTLSLDQKTALLSQIGQNFDGLDEIISAM

KDHGLAGTLLTTFQQLLDGFDRYTRHQLKNAWSQWFMKLQQGEANGGEDAELQANMLNICAGLIAFNEDVLSHHEYTALSTLTNKICKRLTQIQDKKMLEVVEGSIKDKELEQD

MQALVKLVLEENGGGMDRSIKQTFLSVFKTFYYSAYHDDETTDAHIFKVLFGPVV*

>*Salvia officinalis Kaurene synthase like*

ATGCTTCTTACCTTCAACATCACCGATGCCACTCTCTCGCATGGAGTAATTCTGAGAAGGAGAGAGAATTTTCCACGTCATGCATTCCAAATCTTCCCGGCCATCGCCGCTACTAGGCGATCGTTTAACGCCGTTTGCAGCCTCGCAACTCCTCCAACTGATTTGATCGGGAAAATAAAAGAGAAATTCAACGGGAAAAATGATAATCCTCTGGCTGCCGCTGCGGCCATCCAATCCGCGGCGAATATACCATCGAGCCTGTGTATAATCGACACCGTCCAGAGGTTGGGTGTCGACCGATACTTCCAATCCGAAATCGACTCAATTTTAGAGGAAACATACAGATCATGGAGAGAGAAAGATAGCGAAATATATTCGGACGTTACTACTCATGCAATGGCGTTCAGACTTTTGCGAGTAAAAGGATATGAAGTTTCATCAGAGGAATTGGCTCCGTATGCTGAGCAAGAGCGTGTTGATCTTTTAAGAGGAACGATTGACGTGTCGACGGTGATCGAGCTTTACAGAGCAGCACAAGAGAGAATAAGTGAAGAAGAAAGCAGTCTTGAGAAACTACTTGGTTGGACAACCACCTTTCTCAAGCAACAGTTGCTCACCAACTCCATTCCTGACAACAAGTTGCACAAACAGGTGGAATACTACTTGAAGAACTACCATGGGATATTAGACAGAATGGGAGTTAGACGAAACCTCGACCTATATGACATAAGCCATTATCGATCTCTGAGAGCTCGGTTTCCTAATCTGTGTAATGAAGAATTCCTGTCATTTGCGAGGCAAGATTTTAATATGTGCCAAGCCCAGCACCGGGAAGACCTTGAGCAACTGCAGAGGTGGTATTCTGATTGTAGGTTGGACACATTGAAGTTTGGAAGAAATGTTCTGCGCGTTGCTAATTTTTTGACTTCAGCAATTATTGGTGATCCCGAATTGTCTGAAGTTCGTATAGTTTTTGCCCAACATATTATTCTCGTTACACTAATTGATGATTTATTCGATCATGGCGGAACTAAGCAAGAGTCATACAAGATCCTTGAATTAGTAAAAGAATGGAAAGAGAAGAGCGCTGCAGAATATGGTTGCGAGGAAGTTGAAATCCTTTTCACAGCGGTATACAACACAGTGAATGAAGTGGTAGAGAGGACTCATGCCGCACAAGGGCGCAGTGTCAAAGACTTTCTAATTAAACTGTGGGTTCAAATCCTATCAATTTTCAAGATAGAATTAGATACATGGAGCGATGAGACGGAACTGAGCTTGGATGAATACTTGTCTAATTCGTGGGTGTCAATTGGGTGCAGAATCTGCATTCTCATGTCGATGCAATTCATGGGTATAAAATTAACCGATGAAATGCTTCTGAGTGAAGAGTGCATCGATTTGTGTAGGCATGTTTCAATGGTCGACCGCCTGCTCAACGACGTGCAGACCTTTGAAAAGGAACGCAAGGAAAATACAGGAAATAGCGTGAGCCTTCTGCTAGCAGCTAACAAGGACGACAGCGCCTTTACCGAAGAGGAAGCTATTACAAAGGCAAAAGAAATGGCGGAATGGAACAGGAGACAGCTGATGAAGATTGTGTATATAAAAGGAAACAAATTCCCAAGAAAATGCAGAGATATGTTTCTCAAGGTATGCAGGATTGGGTGTTACTTGTATGCAAGCGGCGATGAATTCACATCTCCACAACAAATGATGGAAGATATGAAATCCTTGGTTTATGAGCCCGTTGGAGAATAGGAGCTATCTTTCTAG

MLLTFNITDATLSHGVILRRRENFPRHAFQIFPAIAATRRSFNAVCSLATPPTDLIGKIKEKFNGKNDNPLAAAAAIQSAANIPSSLCIIDTVQRLGVDRYFQSEIDSILEETYRSWREKDSEIYSDVTTHAMAFRLLRVKGYEVSSEELAPYAEQERVDLLRGTIDVSTVIELYRAAQERISEEESSLEKLLGWTTTFLKQQLLTNSIPDNKLHKQVEYYLKNYHGILDRMGVRRNLDLYDISHYRSLRARFPNLCNEEFLSFARQDFNMCQAQHREDLEQLQRWYSDCRLDTLKFGRNVLRVANFLTSAIIGDPELSEVRIVFAQHIILVTLIDDLFDHGGTKQESYKILELVKEWKEKSAAEYGCEEVEILFTAVYNTVNEVVERTHAAQGRSVKDFLIKLWVQILSIFKIELDTWSDETELSLDEYLSNSWVSIGCRICILMSMQFMGIKLTDEMLLSEECIDLCRHVSMVDRLLNDVQTFEKERKENTGNSVSLLLAANKDDSAFTEEEAITKAKEMAEWNRRQLMKIVYIKGNKFPRKCRDMFLKVCRIGCYLYASGDEFTSPQQMMEDMKSLVYEPVGE*

>*Salvia officinalis ferruginol synthase*

ATGGATCCCTTCCCTCTTCTAGCTGCCGCCTTGTTCATCGCGGCGACATGGTTCATCACCTTCAAACGGCGGCGAAACCTCCCCCCGGGCCCATTCCCGTACCCGATCGTGGGCAACATGCTCCAGCTGGGGTCCCAGCCCCACGAGACATTCGCGAAGCTCTCAAAGAAGTACGGCCCTCTGATGTCCATCCATCTCGGCAGCCTTTACACCGTGATCGTCTCCTCCCCGGAGATGGCCAAGGAGATCATGCACAAATACGGGCAGGTCTTCTCGGGGCGCACCATCGCCCAGGCCGTCCACGCGTGCGACCACGACAAGATCTCGATGGGGTTCCTCCCCGTCGGGGCCGAGTGGCGTGACATGCGCAAGATCTGCAAGGAGCAGATGTTCTCGCACCAGAGCATGGAGGACAGCCAGAACCTCCGCAAGCAGAAGCTGCAGCAGCTGCTCGACTACGCCCAAAAATGCTCCGAGGAAGGCCGGGGCATCGACATCCGCGAGGCCGCCTTCATCACCACGCTCAACCTCATGTCCGCCACGCTCTTCTCTATGCAGGCCACCGAGTTCGACTCCAAGGTCACCATGGAGTTCAAGGAGATCATCGAGGGCGTCGCTAGCATCGTCGGCGTCCCCAACTTCGCCGACTACTTCCCCATCCTCCGCCCCTTCGACCCGCAGGGGGTCAAGCGCAGGGCGGATGTTTACTTCGGCAGATTGCTCGGATTAATCGAGGGCTATCTCAATGAAAGAATTGAATTTAGGAAGGCGAATCCTAATGCTCCGAAGAAGGATGACTTTTTGGAGACGTTAGTCGACGCCCTTGACGCCAAAGACTACAAGTTGAGGACCGAACACCTAACCCATCTCATGCTGGACTTGTTCGTGGGAGGATCTGAAACTAGCACGACAGAGATCGAGTGGATAATGTGGGAACTGGTGGCGAGCCCGGAGAAGATGGCGAAGGTGAAGGCAGAGCTGAAGAGCGTGATGGGGGGGGAGAAGGTGGTGGACGAGTCGATGATGCCGAGGCTGCCGTATCTGCAAGCAGTGGTGAAGGAGTCGATGCGTCTCCACCCGCCGGGCCCACTGCTCCTCCCGCGAAAGGCGGAGAGCGATCAGGTGGTGAACGGCTACCTCATCCCCAAGGGGGCTCAGGTGCTCATCAACGCGTGGGCCATGGGCAGGGACTCCAGCCTCTGGAAGAATCCGGACTCGTTCGAGCCCGAACGCTTCCTTGACCAGAAGATTGACTTCAAGGGCACGGATTACGAGCTCATCCCATTCGGGTCGGGTAGAAGGGTCTGCCCGGGGATGCCCTTGGCCAACCGAATCCTCCACACCGTCACGGCCACTCTGGTTCATAACTTCGATTGGAAACTGGAAAGGCCCGAAGCCAGCGATGCACACAAAGGTGTGTTGTTTGGGTTTGCGGTGCGAAGGGCGGTTCCGCTCAAGATCGTTCCGATTAAGGCGTGA

MDPFPLLAAALFIAATWFITFKRRRNLPPGPFPYPIVGNMLQLGSQPHETFAKLSKKYGPLMSIHLGSLYTVIVSSPEMAKEIMHKYGQVFSGRTIAQAVHACDHDKISMGFLPVGAEWRDMRKICKEQMFSHQSMEDSQNLRKQKLQQLLDYAQKCSEEGRGIDIREAAFITTLNLMSATLFSMQATEFDSKVTMEFKEIIEGVASIVGVPNFADYFPILRPFDPQGVKRRADVYFGRLLGLIEGYLNERIEFRKANPNAPKKDDFLETLVDALDAKDYKLRTEHLTHLMLDLFVGGSETSTTEIEWIMWELVASPEKMAKVKAELKSVMGGEKVVDESMMPRLPYLQAVVKESMRLHPPGPLLLPRKAESDQVVNGYLIPKGAQVLINAWAMGRDSSLWKNPDSFEPERFLDQKIDFKGTDYELIPFGSGRRVCPGMPLANRILHTVTATLVHNFDWKLERPEASDAHKGVLFGFAVRRAVPLKIVPIKA

>*Salvia officinalis* CYP76AK6 CDS-1503bp

ATGCAAGTTCTCATCCTTCTTTCTCTGGCCTTCCTAGCATCATGTGTCGTGGCCTACTCGCGACGGCGGCCGGGGGGTCGTGGCGCCGGCGATCTCCCCCCGGGGCCGCCCCGTCTCCCGATCATCGGCAACATGCTCCAACTCGGCCAAAACCCCCACAAGTCCCTCGCCCACCTCGCCAAAACCTACGGCCCCTTGATGTCCCTCAAGCTCGGGAACCAATTCGCCGTCGTCGTCTCCTCCCCGGAGATGGCGAGGGAAGTTCTGCAGCGGCACAGCCTCGTCTTCTCGAGCCCGTGCGCTCCGATCGCAGTGCAAATACTTGGCCACGGCGAGGTCTCTATGAACATGCTCCCCGCCACCTCCCCTATATGGAAAAAGATTCGGAAGATAGCGAGGGAGAAGCTCTTCTCTAACCAAGCTCTCCACGCCACCCGAGCCATCCGGCGGGAGAGGCTGCGGAAGCTGGCCGACTACGTCGGCCGGTGCAGCGGCGCCATGAATGTGGGAGAGGCCACCTTCACCACCATGTCCAACCTCATGTTTGCTACCCTCTTTTCCGTCGAGATCACCCAATACGCCGACTCAGATTCCGACTCCGGCGTTAATAAGAAATTCAGGGAGCATGTAAATGCCATCACAAGGTATATGGGTGTTCCCAACATAGCAGATTTCTTCCCCATCTTTGCCCCTTTTGATCCACAGGGATTGAGACGGAAGCTCACTTATCACCTCGGGAGTCTGCTGGAGTTGGTGCAGAGCCTTATCGAGCAGCGGCTGCGAGCTCGAAACGCGGCGACTTACCGGAAGAAGGATGATTTCCTGGAAATGCTCCTCGACCTCTCCGAAGGAGATGAGTATGATTTGAGCGTTAATGAAATTAAGCATTTGTGTGTGGACTTAATCATTGCGGGATCTGACACAAGTGCAGCCACAACCGAATGGGCAATGGTGGAATTACTACTCCACCCCGACAAACTGGCAAAGCTAAAAGCAGAGCTGAAGAGTGTTGTTGGAGACAAAAGCATCATCGAAGAATCAGACATCTCCGAACTTCCATACTTGCAAGCCACCGTAAAAGAAGTGCTCCGCTACCACCCCGCCGCGCCCCTATTAGCTCCTCATGTCGCAGAAGAGGAAACGCAACTAAATGGATATATAATCCCCAAAAATACAAAAATATTTATCAACGATTGGACAATTTCAAGAGATCCGAGCATATGGAAGAATCCCGAGATGTTTGAGCCTGAACGATTTTTAAATAACGATATAGATTTTTGTGGCCAGCATTTTGAGCTGATTCCATTTGGATCAGGGCGAAGAATTTGCCCCGGGTTGCCCCTAGCTAGCCGCATGCTCCATTGTATGGTGGCAACTCTGTGCCATAACTTTGATTGGGAACTTGAAAAAGGGACTGAATCCAAACAACTCCAAAGAGAAGATGTGTTTGGACTAGCACTGCAGAAGAAAATCCCCCTAAGAGCTATTCCCATCAAAGTTTGATGGTTATATGACTTGTATACTTGATATGA

MQVLILLSLAFLASCVVAYSRRRPGGRGAGDLPPGPPRLPIIGNMLQLGQNPHKSLAHLAKTYGPLMSLKLGNQFAVVVSSPEMAREVLQRHSLVFSSPCAPIAVQILGHGEVSMNMLPATSPIWKKIRKIAREKLFSNQALHATRAIRRERLRKLADYVGRCSGAMNVGEATFTTMSNLMFATLFSVEITQYADSDSDSGVNKKFREHVNAITRYMGVPNIADFFPIFAPFDPRRKLTYHLGSLLELVQSLIEQRLRARNAATYRKKDDFLEMLLDLSEGDEYDLSVNEKHLCVDLIIAGSDTSAATTEWAMVELLLHPDKLAKLKAELKSVVGDKSIIEESDISELPYLQATVKEVLRYHPAAPLLAPHVAEEETQLNGYIIPKNTKIFINDWTISRDPSIWKNPMFEPERFLNNDIDFCGQHFELIPFGSGRRICPGLPLASRMLHCMVATLCHNFDWELEKGTESKQLQREDVFGLALQKKIPLRAIPIKV*
