## Supplemental Table for "Pathway reconstitution in *Salvia officinalis* and *Nicotiana benthamiana* shows host-dependent partitioning of abietane diterpenes"

**Supplementary Table S1:** Percent amino acid sequence identity of the SoKSL when compared to orthologous candidates across the *Salvia* genus.

| **Species** | **NCBI Accession number** | **Identity (%)** |
| --- | --- | --- |
| *Salvia mitiorrhiza* | C8XPS0.1 | 77 |
| *Salvia rosmarinus* | AHL67263.1 | 87 |
| *Salvia fruticosa* | AJQ30185.1 | 98.29 |
| *Salvia officinalis KSL2* | WEQ50538.1 | 99 |
| *Salvia pomifera* | AJA38249.1 | 96.75 |
| *Salvia yangii* | AZB50374.1 | 85.49 |

**Supplementary Table S2:** Percent amino acid sequence identity of the *So*HFS when compared to orthologous candidates across *Salvia* genus.

| **Species** | **NCBI Accession number** | **Identity (%)** |
| --- | --- | --- |
| *Salvia mitiorrhiza* | S4UX02.1 | 80 |
| *Salvia rosmarinus* | AJQ30188.1 | 92 |
| *Salvia fruticosa* | A0A0C5QRZ2.1 | 98 |
| *Salvia pomifera* | A0A0S1TP26.1 | 99 |

**Supplementary Table S3:** Percent amino acid sequence identity of the *So*CYP76AK6 when compared to orthologous candidates across *Salvia* genus.

| **Species** | **NCBI Accession number** | **Identity (%)** |
| --- | --- | --- |
| *Salvia fruticosa* | [A0A1D8QMD1.1](https://www.ncbi.nlm.nih.gov/protein/A0A1D8QMD1.1?report=genbank&log$=protalign&blast_rank=1&RID=8F7UT5JN014) | 97.20 |
| *Salvia rosmarinus* | A0A1D8QMG4.1 | 78.50 |
| *Salvia hispanica* | XP_047976334.1 | 73.36 |
| *Salvia splendens* | XP_042016944.1 | 73.96 |

**Supplementary Table S4: HPLC** quantification of CO and CA in *S. officinalis* and *N. benthamiana*

| Samples | Carnosol (microgram /100mg of leaves) | Carnosic acid (microgram/100mg of leaves) |
| --- | --- | --- |
| *EV* | 16 | 9 |
| *KSL* | 218.46 | 14.52 |
| *KSL AS* | 5.48 | 7.36 |
| *HFS* | 213.5 | 79.5 |
| *HFS AS* | - | 3.00 |
| *CYP76AK6* | 38.9 | 143 |
| *CYP76AK6 AS* | 5.00 | - |
| *KSL: HFS* | 102.60 | 286.45 |
| *KSLAS: HFSAS* | 25.00 | 2.62 |
| *3 (KSL: HFS: CYP76AK6)* | 44 | 399 |
| *3*  *(KSLAS: HFSAS: CYP76AK6AS)* | 1 | - |
| *4*  *CPS: KSL: HFS: CYP76AK6* | 80 | 330 |
| *N. benthamiana*  *(4 genes coinfiltration)* | 3 | 1550 |

**Supplementary Table S5:** LC-HRMS analysis of various diterpenoids detected in *Salvia officinalis* tissues infiltrated with pBI121::*SoKSL*, pBI121::*SoKSLAS,* pR1I101-AN::*SoHFS*, pRI101-AN::*SoHFSAS* and pBI121:EV, pBI121:*SoCYP76AK6*, pBI121:*SoCYP76AK6AS,* *SoKSL: SoHFS: SoCYP76AK6, SoKSLAS: SoHFSAS: SoCYP76AK6AS.*

| **Metabolite** | **Molecular weight (g/mol)** | **Formula** | **pBI121:*EV*** | **pBI121:*SoKSL*** | **pBI121: *SoKSLAS*** | **pRI101-AN::*SoHFS*** | **pRI101-AN:: *SoHFSAS*** | **pBI121:*SoCYP76AK6*** | **pBI121:*SoCYP76AK6AS*** | **pR101-AN: *SoKSL:* pBI121: *SoHFS*** | **pR101-AN: *SoKSL AS:* pBI121: *SoHFSAS*** | ***SoKSL:SoHFS:SoCYP76AK6*** | ***SoKSLAS:SoHFS AS:SoCYP76AK6AS*** |
| --- | --- | --- | --- | --- | --- | --- | --- | --- | --- | --- | --- | --- | --- |
| Sugiol | 300.4 | C20H28O2 | 1.38E+04 | 5.11E+04 | 3.14E+04 | 3.16E+04 | 3.96E+04 | 3748778 | 64449555 | 3.77E+04 | 2.52E+04 | 19801385 | 1850028 |
| Salviol | 302.5 | C20H30O2 | 2.99E+04 | NA | 3.26E+03 | 3.20E+03 | NA | 0 | 0 | NA | 3.34E+05 | 29908544 | 9650191 |
| 11-hydroxy ferruginol | 302.5 | C20H30O2 | 2.99E+04 | 6.80E+04 | 3.26E+03 | 3.20E+03 | NA | 0 | 0 | NA | 0 | 33146551 | 0 |
| Rosmariquinone | 282.38 | C20H30O2 | 6.01E+03 | 2.11E+04 | 1.73E+04 | 6.53E+03 | 9.00E+03 | 0 | 0 | 1.88E+03 | 1220 | 0 | 0 |
| 12- methoxy carnosic acid | 346.5 | C21H30O4 | 7.74E+07 | 5.07E+07 | 1.97E+07 | 8.44E+07 | 9.60E+07 | 3104645 | 0 | 1.43E+04 | NA | 9.42E+08 | 0 |
| **Metabolite** | **Molecular weight (g/mol)** | **Formula** | **pBI121:*EV*** | **pBI121:*SoKSL*** | **pBI121: *SoKSLAS*** | **pRI101-AN::*SoHFS*** | **pRI101-AN:: *SoHFSAS*** | **pBI121:*SoCYP76AK6*** | **pBI121:*SoCYP76AK6AS*** | **pR101-AN: *SoKSL:* pBI121: *SoHFS*** | **pR101-AN: *SoKSL AS:* pBI121: *SoHFSAS*** | ***SoKSL:SoHFS:SoCYP76AK6*** | ***SoKSLAS:SoHFS AS:SoCYP76AK6AS*** |
| 7-O-methyl rosmanol | 360.4 | C21H28O5 | 9.42E+02 | 3.62E+03 | 6.90E+02 | 2.49E+03 | 1.55E+03 | 0 | 0 | 1.88E+03 | 1.22E+03 |  | 0 |
| Rosmanol | 346.4 | C20H26O5 | - | - | - | - | - | - | - | - | - | 42658625 | 10465207 |
| Rosmadial | 344.4 | C20H24O5 | - | - | - | - | - | - | 23273959 | - | - | 64011940 | - |
| Galdosol | 344.4 | C20H24O5 | - | - | - | - | - | 31880139 | - | - | - | - | - |
| 5,6,7,10-tetrahydroxyrosemariquinone | 302.41 | C19H26O3 | 3.17E+03 | 1.15E+04 | 2.72E+03 | 5.92E+03 | 6.16E+03 | 12131770 | 4965569 | 1.05E+04 | 8.63E+03 | 85426611 | 14627037 |
| Rosmaridiphenol | C20H28O3 | 316.43 | 1.07E+04 | **-** | **-** | **-** | **-** | 1.35E+04 | **-** | **-** | **-** | 30987075 | 3113562 |
| 11,12-di-O-methylisorosmanol | C22H30O5 | 374.47 | - | **-** | **-** | **-** | **-** | - | **-** | **-** | - | 17003033 | 2298179 |

| Genes | Primer sequences |
| --- | --- |
| ***Elongation factor A (EFα)*** | F: TTGTTGCCATTGACATCTTCACTT  R: CTCTCCCATGGCTGACATAACACT |
| ***1-deoxy-D-xylulose-5-phosphate synthase (DXS)*** | F: GCTAATCTCGTTGAGGGCTCG  R-TCACGGAGCCATCAGTGTTCG |
| ***1-deoxy-D-xylulose-5-phosphate reductoisomerase (DXR)*** | F: GATGGCCCGACATGAGACTT  R: CCAGCTCGTCCAGCAGCATAA |
| ***3-Hydroxy-3-methylglutaryl coenzyme A reductase(HMG CoA)*** | F:AAACTAACGTCGCCGCCCTC  R: AAGGGTTCAACTACGAGGCC |
| ***Geranylgeranyl pyrophosphate* (*GGPPS*)** | F: GCTGCATTGTTAGAGGCCTC  R: CCCAACTCCTCCGAAGACTT |
| ***Copalyl diphosphate synthase (CPS)*** | F: GACCTCTATGTCCTCTCTAAA  R:CCTCTATCTTTTCATTCACCTC |
| ***Kaurene Synthase Like* (*KSL*)** | F: AGCACCGGGAAGAACTTGAG  R: GCAACGCGCAGTACATTTCT |
| ***Ferruginol synthase* (*HFS*)** | F: AACGCTTCCTTGACCAGAAG  R: TCACGCCTTAATCGGAACG |
| ***CYP76AK6/8*** | F: GCCAGCATTTTGAGCTGATTC  R: GCTCTTAGGGGGATTTTCTTCTG |
| ***SoHFS* overexpression** | F:GGTACCATGGACCCATTCCCTCTTGTAG  R: GGATCCTCACGCCTTAATCGGAAC |

**Supplementary Table S6**: RT-PCR primers and cloning primers used in this study

**Supplementary Table S6**: RT-PCR primers and cloning primers used in this study

**Continued….**

| Genes | Primer sequences |
| --- | --- |
| *SoHFS AS* | F: CATATGTCACGCCTTAATCGGAAC  R: GGATCCATGGACCCATTCCCTCTTGTAG |
| *SoKSL* overexpression | F: CGACTCTAGAGGATCATGCTTCTTACCTTCAACATCACCGA  R: AAGGCGTGGATCTAGTAACATAGATGACACCGCGC |
| *SoKSL AS* | F: CACGGGGGACTCTAGACTAGAAAGATAGCTCCTATTCTCCAACGG R: GACCACCCGGGGATCCATGCTTCTTACCTTCAACATCACCGA |
| *SoCYP76AK6* overexpression | F: CACGGGGGACTCTAGATGCAAGTTCTCATCCTTCTTTCTCT  R:GACCACCCGGGGATCTCATATCAAGTATACAAGTCATATAACCATCAAACTTTGATGG |
| *SoCYP76AK6 AS* | F:CACGGGGGACTCTAGATCATATCAAGTATACAAGTCATATAACCATCAAACTTTGATG  R:GACCACCCGGGGATCCATGCAAGTTCTCATCCTTCTTTCTCTG |
| pUC19/mCherry: *SoKSL* | F: AACTTTAAGAAGGAGATGCTTCTTACCTTCAACATCACCG  R: GCCCTTGCTCACCATTAAACCAAGGATTTCATATCTTCCATCATTTGTTGT |
| pUC19/mCherry: *SoHFS* | F: AACTTTAAGAAGGAGATGGATCCCTTCCCTCTTCTAGC  R: GCCCTTGCTCACCATCGCCTTAATCGGAACGATCTTGAG |
| pUC19/mCherry: *SoCYP76AK6* | F:AACTTTAAGAAGGAGATGCAAGTTCTCATCCTTCTTTCTCT  R:GCCCTTGCTCACCATAACTTTGATGGGAATAGCTCTTAGGGG |
